# Robust assembly of plant plastomes in yeast for synthetic biology

**DOI:** 10.64898/2026.12.16.774653

**Authors:** Jordyn S. Meaney, Emma J. L. Walker, Rodrigue Y. L. Lefevre-Morand, Vida Nasrollahi, Muhammad Sufyan Tahir, Wesley E. Robertson, Alexander C. Pfotenhauer, Scott C. Lenaghan, Bogumil J. Karas

## Abstract

Synthetic plastomes represent an emerging frontier in plant engineering, offering the potential to redesign chloroplast function and introduce complex, coordinated genetic modifications with applications in biotechnology, agriculture, and environmental sustainability. However, extensive manipulation of plastid genomes remains a significant technical challenge. Here, we evaluated strategies for assembling complete plastomes in two members of the *Solanaceae* family, potato (*Solanum tuberosum*) and tobacco (*Nicotiana tabacum*), using yeast homologous recombination. Three approaches were investigated: transformation-associated recombination (TAR) cloning, PCR-based assembly, and pre-cloned assembly. While TAR cloning and PCR-based methods were unsuccessful in the respective species, the pre-cloned strategy achieved assembly efficiencies of ≥90% for both an engineered potato plastome and a redesigned synthetic tobacco plastome. This approach, adapted from a recently established workflow for constructing *Phaeodactylum tricornutum* chloroplast genomes, demonstrates the feasibility and transferability of extending plastome assembly across distantly related photosynthetic eukaryotes. Successful recovery across yeast and bacterial hosts, together with sustained maintenance of the potato plastome in bacteria, further demonstrates the utility of microbial chassis for iterative plastome engineering. Given the conservation of plastome architecture across plant lineages, this framework is broadly applicable to the assembly of higher plant plastomes. Establishing a reliable method for synthetic plastome assembly represents an important first step toward overcoming the practical barriers to engineering synthetic chloroplasts and, ultimately, synthetic plants.

**GRAPHICAL ABSTRACT:** 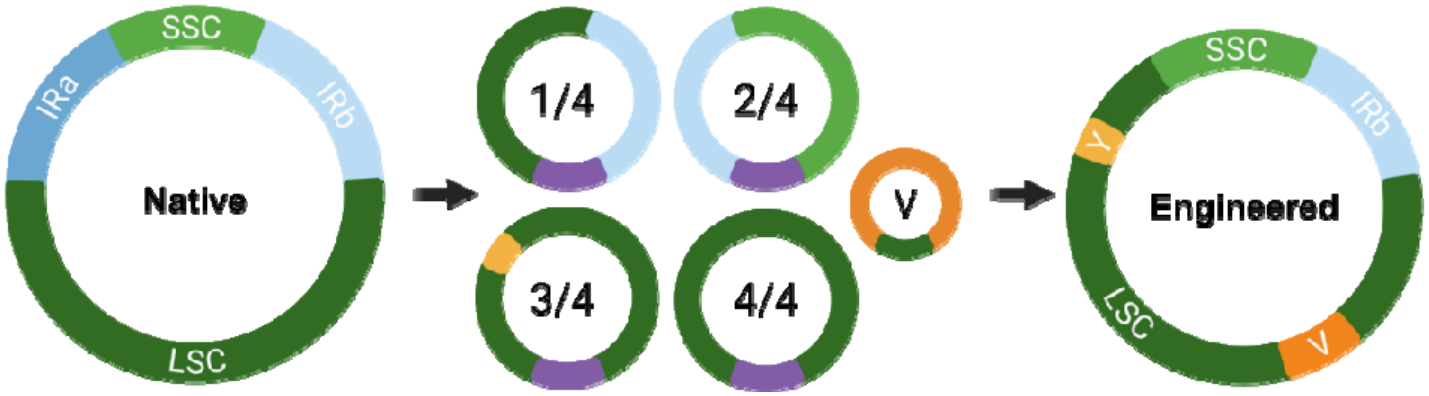

## INTRODUCTION

Synthetic biology has progressively expanded the scale at which biological systems can be designed and manipulated, moving beyond individual genes and genetic circuits towards large genomic regions and entire genomes. Genome-scale engineering provides a framework for the coordinated design and comprehension of biological systems, encompassing strategies such as genome minimization, refactoring and recoding, large-scale restructuring, and the integration of novel genetic pathways and regulatory networks. Collectively, these approaches enable simultaneous reprogramming of biological systems through concerted modifications to genomic content, expression, organization, and architecture, creating opportunities to fundamentally redefine cellular properties and functions. Advances in DNA synthesis, assembly technologies, and genome editing have enabled increasingly ambitious genome engineering efforts, from the synthesis of the bacteriophage φX174 genome (5.4 kb) to the construction of synthetic bacterial genomes (0.5–4 Mb) and the ongoing reconfiguration of the *Saccharomyces cerevisiae* genome (12 Mb)^1–5^. Extending genome-scale engineering to plants would open new avenues for improving crop productivity, nutritional quality, and environmental resilience, as well as harnessing them as biofactories for the production of high-value compounds^6,7^. Realizing this potential will require new approaches for engineering plant genomes, with plastids offering a particularly compelling target given their central roles in photosynthesis, metabolism, and stress responses^8^.

Building on the physiological importance of plastids, the unique properties of these relatively simple, compact organellar genomes (known as plastomes) can be leveraged to offer clear advantages over nuclear genomes for genetic engineering^9^. High plastome copy number, reaching up to thousands of copies per cell, enables substantial dosage effects, while the absence of epigenetic regulation promotes stable expression^10–12^. Prokaryotic-like gene organization permits coordinated gene expression, and compartmentalisation provides a distinct biochemical environment for engineered pathways^13^. Furthermore, predominantly maternal inheritance limits pollen-mediated transgene dispersal, conferring an inherent level of biocontainment^14,15^. Since the first demonstration of stable plastid transformation in tobacco more than three decades ago^15^, plastome engineering has relied primarily on biolistic delivery of DNA constructs and their integration by homologous recombination (HR)^12^. This approach has enabled targeted transgene insertion, disruption or replacement of endogenous sequences, and expression of multigene constructs, supporting applications from recombinant protein production to the engineering of metabolic pathways and agronomic traits^9,16–18^. More recently, episomal vectors (mini-synplastomes) have been developed that replicate autonomously in plastids, allowing transgenes to be stably maintained without integration into the plastome^19–21^. However, in both cases, the size of the payload has been relatively small. Most constructs are no greater than 10 kilobases (kb), and to our knowledge the largest stably integrated insertion of ∼50 kb was reported only once^22^. This represents only a fraction of a typical plastome, which spans ∼120-200 kb^10^. Extensive plastome redesign using current methods would therefore require numerous successive rounds of transformation, each introducing only limited modifications, thereby constraining the scale and complexity of engineering that can be achieved. This restraint is compounded by the lengthy process of transplastomic plant regeneration, as well as the limited repertoire of effective selectable markers available for plastid transformation^12,23^.

Whole plastome engineering remains largely unexplored, presenting a major opportunity for advancing synthetic biology. Few instances of complete plastome cloning in yeast have been demonstrated in photosynthetic eukaryotes, including the 140-kb *Zea mays* plastome^24^ and the 204-kb *Chlamydomonas reinhardtii* plastome^25^. These early efforts yielded correctly assembled genomes, but at low frequencies and with limited capabilities for iterative design. Recently, Walker et al. established PCR-based and pre-cloned approaches to assemble the 117-kb chloroplast genome of the diatom *Phaeodactylum trictornutum*, both achieving 90–100% assembly efficiency when screening as few as 10 colonies^26^. Notably, the pre-cloned approach enabled individual plastome regions to be independently propagated and modified before whole-genome assembly, providing a flexible framework for large-scale plastome engineering. Importantly, the properties that enable yeast-based assembly of the *P. tricornutum* plastome are shared by plastomes more broadly. Plant plastomes fall well within the size range that yeast can accommodate, as genomes exceeding 1 Mb have been assembled in this host^3,27^, and their moderate GC content (∼35-40%)^28,29^ is also close to that of the yeast genome, avoiding the instability and assembly problems associated with GC-rich DNA^30^. Together, these characteristics suggest that the pre-cloned strategy is a compatible and scalable approach for plastomes across photosynthetic lineages; however, this approach has not yet been investigated for engineering land plants.

Here, we tested different strategies to clone and assemble the chloroplast genome of *Solanum tuberosum* (potato), a widely cultivated dicot crop consumed globally, as a proof of principle for constructing land plant plastomes. With a design that preserved the native plastome sequence with minimal changes, we achieved 90-100% assembly efficiency in yeast and *E. coli* using the pre-cloned approach, matching that reported for *P. tricornutum*^26^. The plastome was stably maintained for at least 60 generations in *E. coli*, and most mutations detected arose from PCR amplification during construction of the intermediate vectors rather than from whole-genome assembly or propagation. Next, to evaluate whether the method extends to more complex synthetic designs, we applied the process to construct a redesigned, synthetic *Nicotiana tabacum* plastome with comparable success. Jointly, these results establish pre-cloned assembly as a robust and transferable platform for engineering plant plastomes. By decoupling modular intermediate vectors from whole-genome assembly, this approach allows regions to be refined independently and recombined in a single assembly step, supporting rapid and efficient iteration. Therefore, this strategy provides a foundation for accelerating design-build-test-learn cycles for creating customized plastomes^31^.

## RESULTS

### Design rationale for cloning the S. tuberosum plastome

The first method we explored for the potato plastome was transformation-associated recombination (TAR) cloning in yeast, which has enabled capture of large nuclear genome regions up to 1.66 Mbp and has previously been demonstrated for cloning the complete mitochondrial genome from *P. tricornutum*^32–36^. Importantly, this approach preserves the native plastome through HR between linearized target DNA and a vector containing homology regions (also known as hooks) corresponding to the 5′ and 3′ termini. Accordingly, a restriction enzyme with a unique recognition site in the native plastid DNA (ptDNA) was selected to facilitate targeted recombination at a defined locus. Two TAR vectors were designed using a pCC1BAC-derived backbone, each incorporating 700 - 750 bp hooks. The cloning vectors were derivatives of the pCC1BAC backbone and contained a centromere (*CEN6*) and an autonomous replication sequence (*ARS4*) for propagation, as well as an auxotrophic marker encoding phosphoribosylanthranilate isomerase (*TRP1*) for tryptophan selection in yeast. The configurations differed in the arrangement of these elements: the first (pTAR1) incorporated CEN-ARS-TRP as a single cassette within the backbone, whereas the second (pTAR2) retained CEN and TRP in the backbone while ARS was positioned between the hooks to reduce background colony formation. Despite several attempts, complete genomes were not recovered on either construct (Figure S1).

We then implemented the pre-cloned strategy for chloroplast genome assembly established by Walker et al.^26^. The construction workflow consisted of two-phases, both mediated by HR in yeast. The native *S. tuberosum* plastome was first partitioned into four fragments that were domesticated to eliminate native restriction sites through PCR amplification and cloned into intermediary vectors, which were subsequently digested to release the fragments for generation of the complete synthetic plastome (Figure 1). Several design considerations informed the synthetic plastome architecture, with the aim of maintaining genome integrity while improving the cloning efficiency and assembly fidelity in yeast. The chloroplast genome in *S. tuberosum* (155 kb), like that of most embryophytes, retains a highly conserved tetrapartite structure comprising a large single-copy region (LSC; ∼86 kb), a small single-copy region (SSC; ∼18 kb) and two inverted repeat regions (IRa and IRb; ∼26 kb) with an average GC content of 37.9%^37^. We elected to remove IRa from the synthetic plastome based on evidence that this element is dispensable for plastome maintenance. Several plant lineages have exhibited evolutionary loss of this element^38,39^, while experimental deletion of one IR copy in tobacco has also been shown to support normal growth phenotypes^40^. Notably, the smaller plastome was maintained at a higher copy number, preserving total plastid DNA content despite the loss of the second ribosomal RNA operon^40^. Exclusion of this large homologous sequence was also expected to reduce the potential for repeat-mediated recombination and associated rearrangement events during yeast assembly.

**Figure 1.**
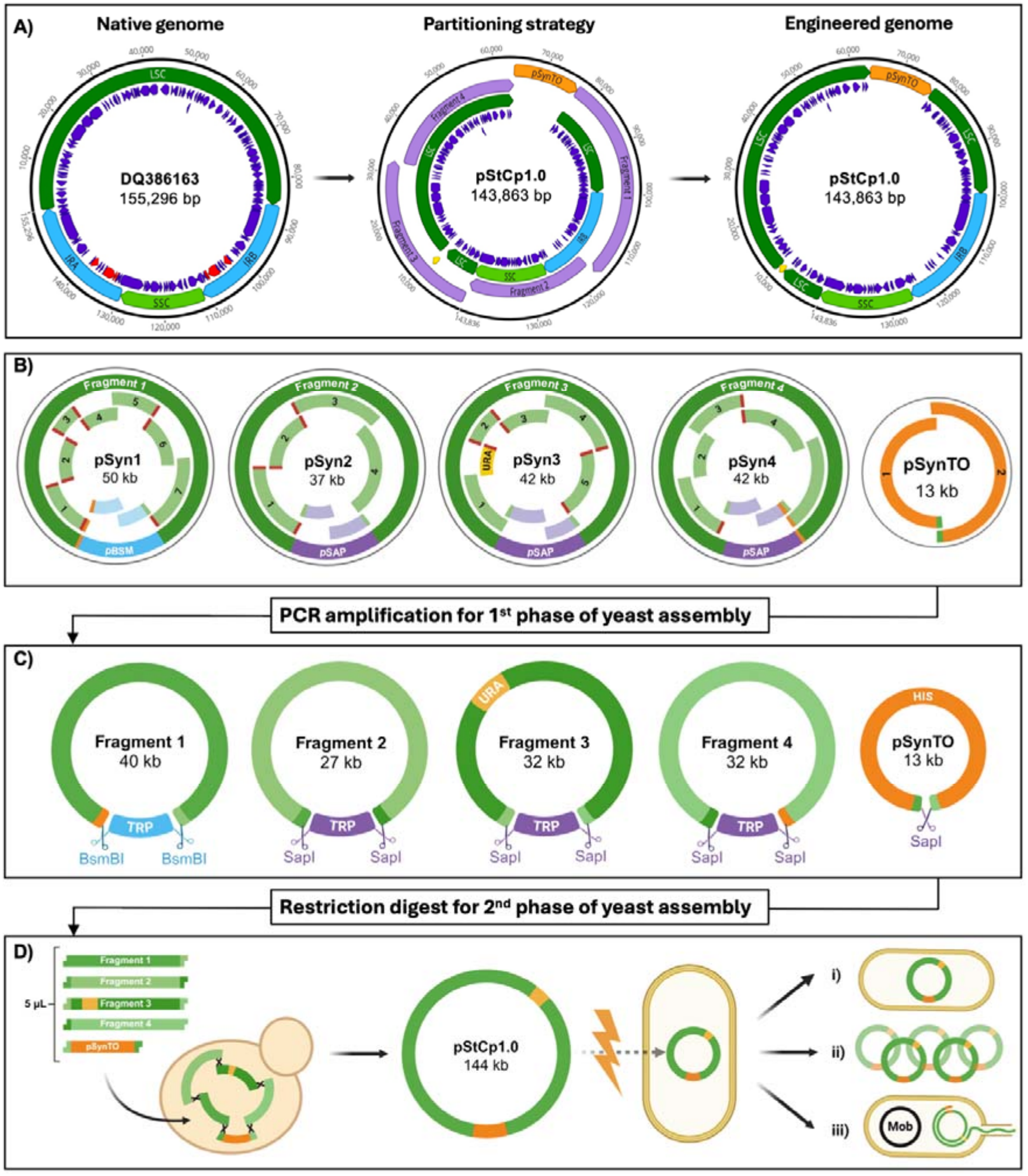
Design and assembly strategy for constructing whole plastomes using a pre-cloned approach. **A)** The native chloroplast genome was partitioned into quarters excluding IRa. The vector backbone (orange) and the uracil (*URA3*; yellow) selection cassette were inserted into non-coding regions within the LCS, on the opposite sides of the genome. The resulting 144 kb genome was designated pStCp1.0. **B)** For the first phase of cloning, the intermediary (pSyn1-4) and destination (pSynTO) vectors were amplified by PCR to domesticate endogenous restriction sites at the fragment termini (red). **C)** For the second stage of cloning, the intermediary vectors were digested to release the chloroplast fragments, and the destination vector was linearized. **D)** The fragments, each containing overlapping regions of homology for whole-genome assembly, were transformed into yeast to recover the engineered plastomes and then transferred to *E. coli* for downstream applications: i) growth analysis, ii) high-copy DNA isolation, and iii) mobilization by bacterial conjugation.

The remainder of the genome was segmented into four approximate quarters (27-40 kb; see Table S1), with boundaries selected according to the frequency and distribution of endogenous Type IIS restriction sites to minimize excessive fragmentation or generation of small amplicons (less than 1 kb), respectively. *BsmBI* sites were domesticated in Fragment 1, whereas *SapI* sites were domesticated in Fragments 2-4, reflecting their occurrences across the native *S. tuberosum* plastome (Figure S2). The four fragments were arranged around a vector backbone, positioned at a *BsmBI* site in an intergenic region between *ycf4* and *cemA* within the LCS, corresponding to the junction between Fragments 1 and 4. Finally, an additional yeast auxotrophic marker – orotidine 5′-phosphate decarboxylase (*URA3*) for uracil selection – was incorporated into Fragment 3, opposite the backbone-encoded marker, to increase selection stringency for correctly assembled constructs^26^. The resulting design established a proof of principle for a pre-cloned approach to plant plastome engineering, retaining the majority of the native plastome sequence while incorporating modifications for modular assembly and propagation, with an overall size reduction of 11.5 kb (Figure 1A).

### Construction of intermediary cloning vectors

Each of the partitioned chloroplast Fragments 1-4 was cloned into an intermediate vector, designated pSyn1 through pSyn4 respectively, allowing the segments to be independently propagated and validated prior to whole-genome assembly. A total of 21 fragments (1.3–8.7 kb) were PCR-amplified from *S. tuberosum* ptDNA, incorporating 60-180 bp of homology between adjacent amplicons for each intermediary vector (Figure 1B). Shorter homology regions were introduced through primer extensions to accommodate domestication mutations or join regions that were non-contiguous, whereas longer overlaps were used for unmodified regions of the plastome. Native restriction recognition sites were disrupted by single-base substitutions introduced through the primer sequences, implementing synonymous changes when sites occurred within coding regions^26^. To facilitate whole-genome assembly in the subsequent cloning phase, additional homology regions were incorporated at the terminal ends of each of Fragments 1–4, with 40–70 bp to the adjacent chloroplast fragment or 20 bp to the destination vector (Figure 1C). Finally, the corresponding restriction sites were incorporated at the junctions between the cloning vector and the chloroplast fragment with opposing orientations to enable predictable excision and generate defined overhangs for seamless whole-genome assembly.

Consistent with the previously described TAR vectors, the cloning vectors here were derived from pCC1BAC and incorporated *CEN-ARS* elements for yeast maintenance and replication as well as an auxotrophic selection marker. Backbone amplicons were split within the selection markers, and the PCR products were treated with *DpnI* to digest methylated template DNA and minimize vector carryover. The intermediary vectors (pSyn1-4) carried the *TRP1* gene for tryptophan selection, whereas the destination vector (pSynTO) carried the imidazoleglycerol-phosphate dehydratase (*HIS3*) gene for histidine selection, thereby reducing the potential for false positive whole-genome assemblies^26^. To construct the complete plastome, the destination vector contained 30 bp homology regions corresponding to the 5’ and 3’ terminal ends of Fragments 1 and 4, respectively, with two oppositely oriented *SapI* sites positioned between them for linearization^26^. In addition, pSynTO harboured an origin of transfer (*oriT*) to enable mobilization between strains using conjugative systems.

Following preparation of the DNA fragments, all five of the vectors were transformed into yeast spheroplasts. DNA from the resulting assemblies was isolated in pools and transferred to *E. coli*. The recovered constructs were subsequently submitted for sequencing to assess assembly accuracy and sequence integrity. Following plasmid verification, growth assays were performed to evaluate the effects of copy number regulation on the intermediary and destination vector on *E. coli* growth under induced and uninduced conditions (Figure 2). pSyn1 exhibited markedly slower growth than the other vectors, reflected by its longer doubling time and reduced growth in the spot assay, where smaller and fewer colonies were observed at the final dilution.

**Figure 2.**
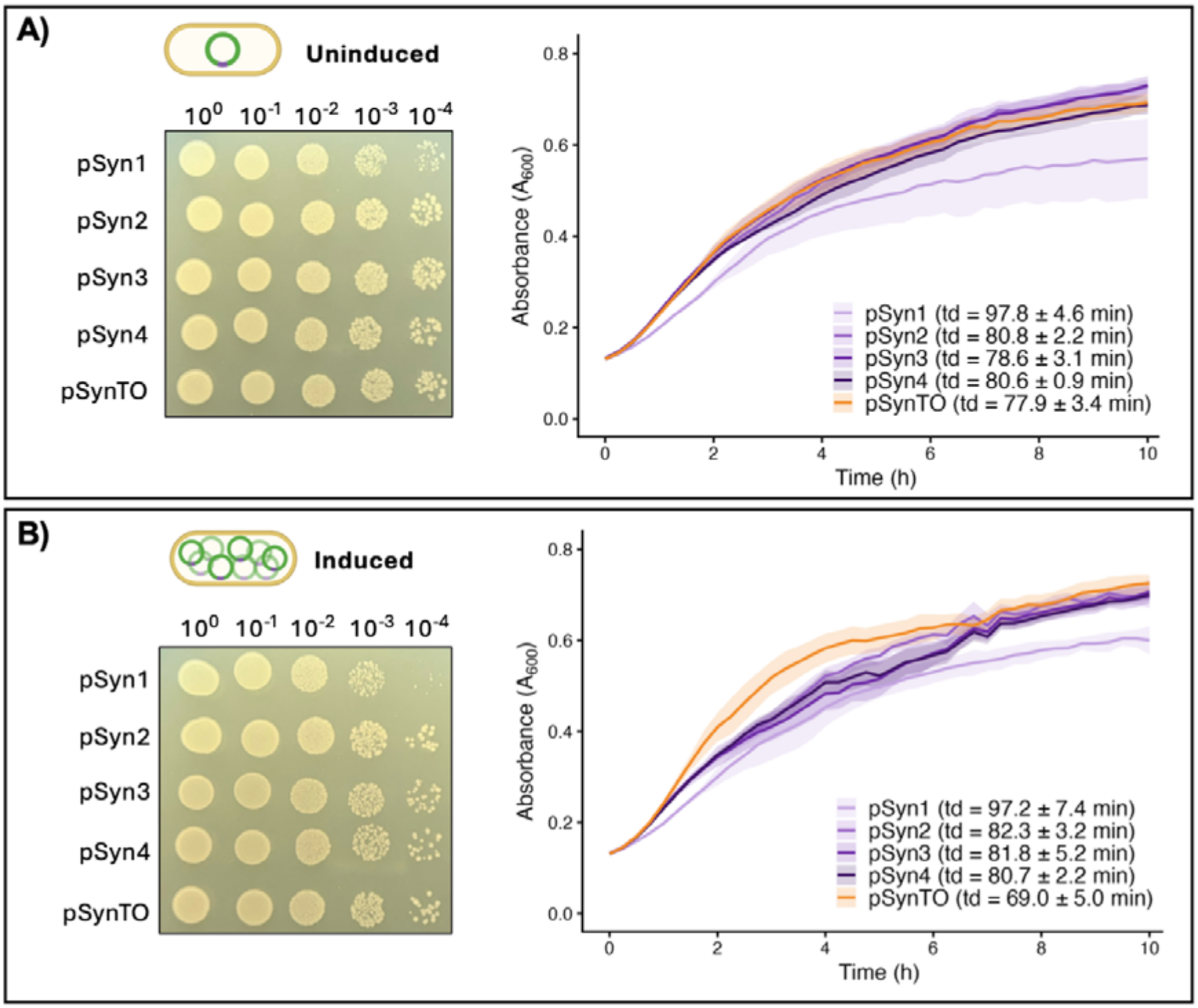
Growth phenotype of *E. coli* strains propagating intermediary and destination vectors. **A)** Uninduced and **B)** arabinose-induced (100 μg mL^-1^) conditions. Each panel shows a spot assay of 10-fold serial dilutions from one representative clone carrying each vector alongside corresponding growth curves generated from absorbance (A_600_) measured at 15-minute intervals for 10 hours. Each time point represents the mean of five technical replicates, with shaded regions indicating the standard deviation and the doubling times (td ± SD) reported. In the uninduced condition, intermediary vectors pSyn2–pSyn4 exhibited growth rates comparable to the destination vector, whereas pSyn1 had a longer doubling time. Upon induction, growth of the pSyn strains remained relatively unchanged, while the destination vector exhibited a reduced doubling time.

### Pre-cloned assembly of potato plastomes

To prepare for whole-genome construction, the intermediary and destination vectors were induced for copy number amplification, followed by DNA isolation and digestion with the respective restriction enzymes (Figure S3).

The resulting linearized fragments were mixed and transformed into yeast spheroplasts to facilitate the final round of HR-mediated assembly. Growth on medium lacking both histidine and uracil was used to select for transformants containing the complete genome (pStCp1.0), yielding hundreds of colonies for each assembly (Figure 3A). Of the first twenty yeast colonies screened by multiplex PCR (MPX), 90–100% produced all the expected amplicons, indicating the presence of all four chloroplast fragments; results from colonies one through ten are shown (Figure 3C). DNA from the first five positive yeast colonies was subsequently transferred into *E. coli*, where MPX screening of the first three clones from each transformation demonstrated that 93% retained all segments of the plastome, as assessed by nine amplicons. Figure 3D shows representative results from a subset of the screened *E. coli* clones. Sequencing was then performed on the first positive *E. coli* clone recovered from each of two positive yeast colonies per assembly to assess the accuracy and integrity of the assembled genomes. Additionally, a *SapI*-domesticated version of pSyn1, designated pSyn1.2, was generated to enable assembly of all four plastome fragments using a single restriction enzyme. Following one-pot digestion, the fragments were combined and transformed into yeast, generating transformants containing the expected plastome fragments (Figure S4).

**Figure 3.**
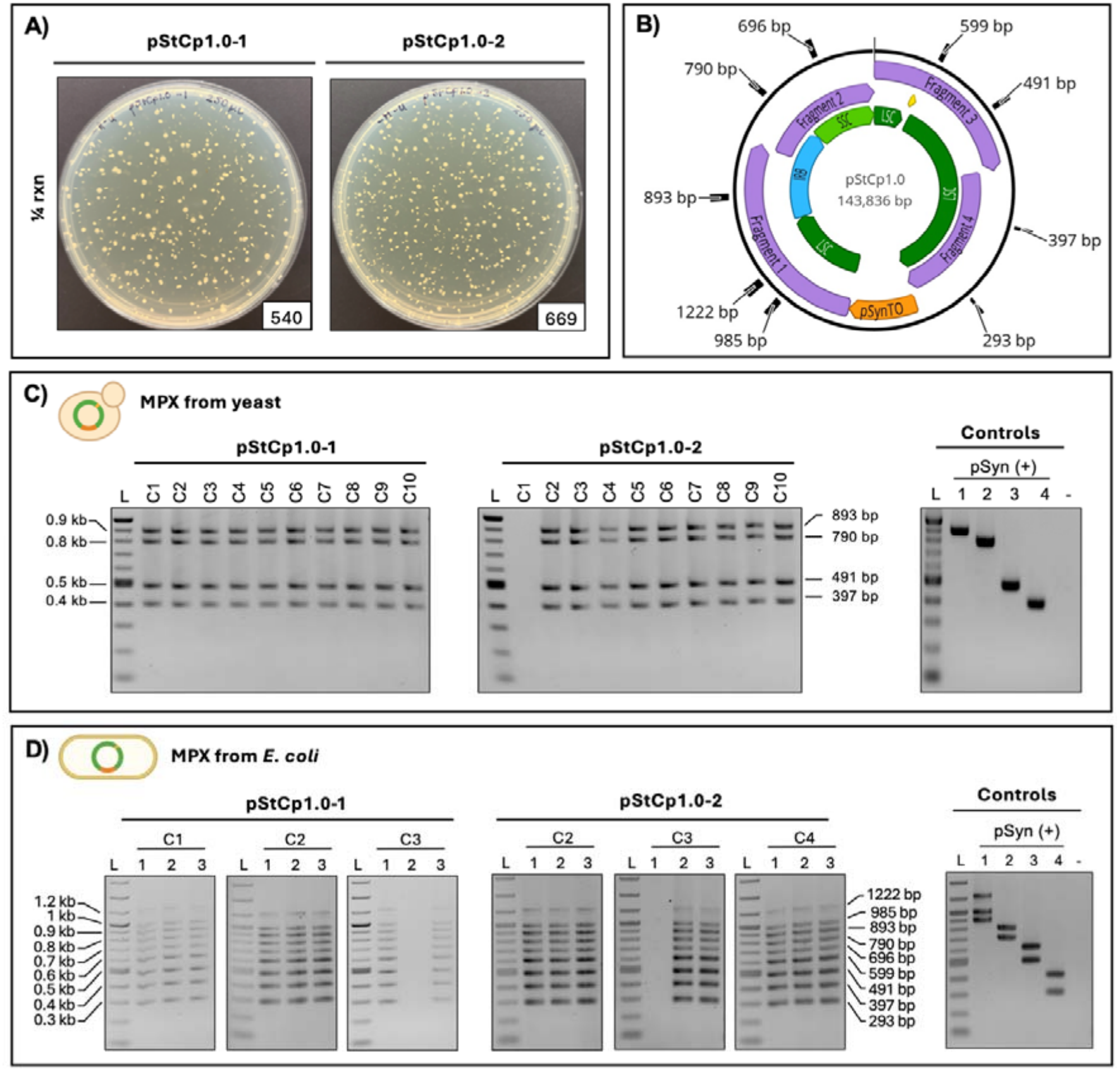
Construction of whole potato plastomes, pStCp1.0, in yeast. Two independent yeast assembly replicates (pStCp1.0-1 and pStCp1.0-2) were performed. **A)** Transformation plates, showing hundreds of single colonies recovered on synthetic dropout medium lacking histidine and uracil (-HIS/URA) using either one quarter or one half the total reaction volume. **B)** Plasmid map displaying the expected sizes and distribution of the internal amplicons used for MPX screening of the four chloroplast fragments. **C)** Gel electrophoresis of MPX products from yeast DNA extracted from the first 20 colonies per replicate. Four amplicons (one per chloroplast fragment) were used to screen the yeast assemblies. All 20 colonies from replicate one and 18 of 20 colonies from replicate two had the expected amplicons. **D)** Gel electrophoresis of MPX products from the first two *E. coli* colonies of five positive yeast colonies. All nine amplicons were used to screen *E. coli* clones. Of the ten total colonies for each assembly, nine screened positive for the complete genome. Intermediary vectors (pSyn1-4) and a no-template sample were included as controls in panels C) and D).

The stability and propagation of *E. coli* pStCp1.0 clones were evaluated using two assays. Plasmid stability was assessed by serially passaging cultures for at least 60 generations, followed by MPX screening of 15 randomly selected colonies from the initial (G0) and final (G60) time points using the nine primer sets shown in Figure 3B. All amplicons were present across the colonies screened for both G0 and G60 timepoints, suggesting that the synthetic plastomes had remained structurally stable during *E. coli* propagation (Figure 4A). In addition, growth curve assays were performed on the four sequenced pStCp1.0 clones and the destination vector under uninduced and induced conditions to determine whether maintenance of the whole plastome imposed a growth burden on *E. coli* (Figure 4B). Under uninduced conditions, the plastome clones exhibited variable growth characteristics, with greater variation in final culture densities and doubling times both above and below that of the empty destination vector. In contrast, induced clones displayed more consistent growth, with slightly longer doubling times and lower final culture densities relative to pSynTO.

**Figure 4.**
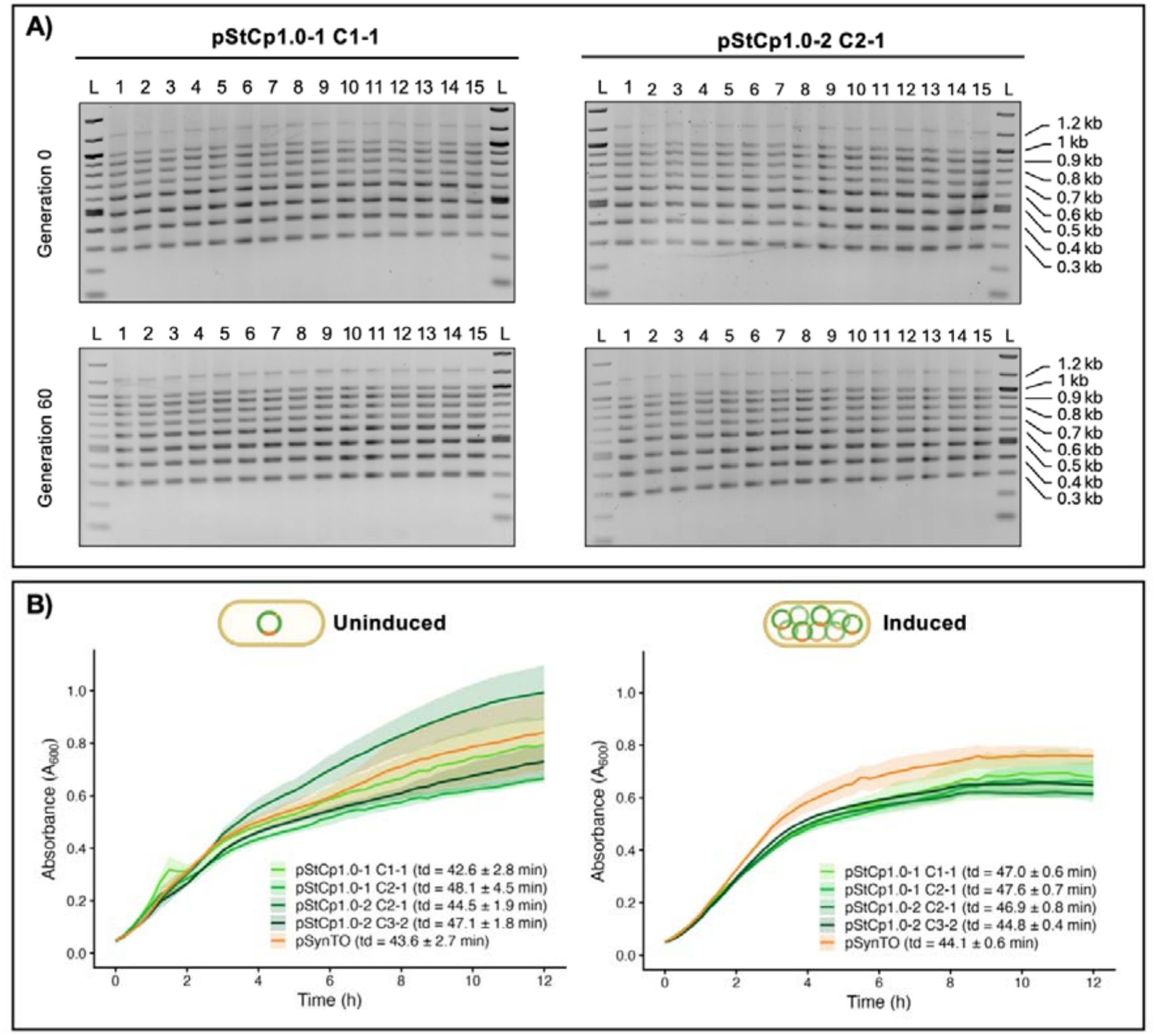
Stability and growth of *E. coli* harbouring synthetic potato plastomes. **A)** Plasmid stability assays of cloned genomes over 60 generations for pStCp1.0-1 C1-1 and pStCp1.0-2 C2-1. Following plasmid transfer from yeast to *E. coli*, 15 individual colonies of each clone were screened with MPX (using the same primer set described in Figure 3) to establish the initial population (G0). The cultures were serial passaged for roughly 60 generations, after which the MPX was performed on an additional 15 colonies (G60) to assess plasmid retention. All colonies demonstrated the expected banding pattern. **B)** Growth curves for two clones from each assembly and pSynTO were generated by measuring the absorbance (A_600_) every 15 minutes for 12 hours in liquid cultures without (uninduced) or with (induced) arabinose (100 μg mL^-1^) supplementation. Each time point represents the mean of six technical replicates, with the shaded regions indicating the standard deviation and the doubling times (td ± SD) reported. In the uninduced state, greater variation in growth and final density was observed, while the induced state demonstrated a slight decrease in growth and final density for all genome harbouring strains relative to the empty vector control.

To further assess the genetic stability of the assembled genomes, clones recovered after 60 generations of propagation (G60) were subjected to sequencing to identify mutations not detectable by the MPX screen. Sequence alignments revealed that most mutations identified in the assembled genomes were already present in the intermediary vectors, suggesting they were introduced during the initial PCR amplification and cloning steps rather than during whole-genome assembly or subsequent propagation. Most of these mutations were single-nucleotide substitutions. A summary of mutation counts across the intermediary vectors, G0 genome clones and G60 genome clones is provided in Table 1, with the detailed mutation analysis presented in Table S4.

**Table 1.** Summary of mutation analysis accumulated during intermediary vector cloning, whole-genome assembly, and propagation. Intermediary vectors were aligned against their corresponding reference sequences, G0 genome clones against their corresponding sequenced intermediary vectors, and G60 clones against their corresponding G0 sequences. All analyses were restricted to chloroplast-derived sequences, excluding vector backbone sequences. Sequence length, pairwise sequence identity (%), and mutation counts are reported for each alignment. Homopolymer-associated insertions and deletions were excluded from mutation counts.

|  | Construct | Length (bp) | Pairwise identity | Number of ptDNA mutations |
|---|---|---|---|---|
| Intermediary | pSyn1 C21 | 40,026 | 99.97% | 2 |
|  | pSyn2 C2 | 27,261 | 99.98% | 2 |
|  | pSyn3 C11 | 32,276 | 99.9% | 4 |
|  | pSyn4 C6 | 31,611 | 99.97% | 3 |
| Whole genome | pStCp1.0-1 C#1-1 G0 | 132,322 | 99.0% | 1 |
|  | pStCp1.0-1 C#2-1 G0 | 130,992 | 99.99% | 0 |
|  | pStCp1.0-2 C#2-1 G0 | 131,324 | 99.99% | 1 |
|  | pStCp1.0-2 C#3-2 G0 | 130,985 | 99.99% | 2 |
| Serial propagation | pStCp1.0-1 C#1-1 G60 | 130,992 | 99.0% | 1 |
|  | pStCp1.0-1 C#2-1 G60 | 130,992 | 99.996% | 1 |
|  | pStCp1.0-2 C#2-1 G60 | 130,992 | 99.995% | 0 |
|  | pStCp1.0-2 C#3-2 G60 | 130,986 | 99.99% | 1 |

### Pre-cloned assembly of a redesigned, synthetic N. tabacum plastome

The initial strategy for assembling the synthetic *N. tabacum* plastome involved PCR-based assembly of 26 parts (3-5 kb in length), each flanked by 150-bp homology regions corresponding to adjacent fragments (Figure S5A). All synthetic parts were chemically synthesized and obtained as individual vectors, which served as templates for PCR. To enable assembly in yeast and subsequent propagation in *E. coli,* the first and last parts (1 and 26) harboured homology arms with a BAC/YAC backbone, which was split into two fragments. After amplification, all 28 PCR products were co-transformed into yeast spheroplasts for whole-genome assembly. Yeast assembly yielded hundreds of individual colonies on dropout media, from which 96 transformants were screened. Genotyping across three distinct assembly junctions identified the most promising clones for subsequent next-generation sequencing analyses. However, this approach yielded zero fully assembled plastomes, with the most complete clone lacking 2 kb of IRa (Figure S5B and C). This deleted region was later restored via lambda red-mediated recombination following transformation into *E. coli*. Overall, this approach highlighted the limited efficiency of a 28-piece PCR-based assembly from synthetic plastome parts.

Next, we sought to extend the pre-cloned strategy to the synthetic *N. tabacum* plastome. Like the potato plastome, the synthetic tobacco plastome was partitioned into four approximately equal fragments, with the *URA3* cassette positioned opposite the vector backbone. To domesticate the sequence, parts that contained endogenous *SapI* recognition sites were modified using *in vitro* overlap-based DNA assembly. Each part was then PCR-amplified, with primers for the terminal regions of Fragments 1 and 4 incorporating 20 bp of homology to the destination vector, pSynTOP3. This modified version of pSynTO contained complementary 30 bp homology regions targeting the ends of parts 1 and 26, corresponding to the *trnfM*–*trnG* intergenic region, to facilitate their capture. Each of the four chloroplast fragments, comprising six to eight parts, were subsequently cloned into the pSAP backbone, as described earlier, generating the intermediary vectors pSynP3-1 through pSynP3-4, alongside pSynTOP3 (Figure 5A). Following restriction digest of each of the vectors (Figure S6), the linearized fragments were combined and transformed into yeast spheroplasts to assemble the complete plastome, pSynP3 (Figure 5B). MPX screening confirmed correct plastome assembly in 90% of yeast colonies, while all *E. coli* transformants derived from the first three positive yeast colonies retained the complete plastome (Figure 5C–E).

**Figure 5.**
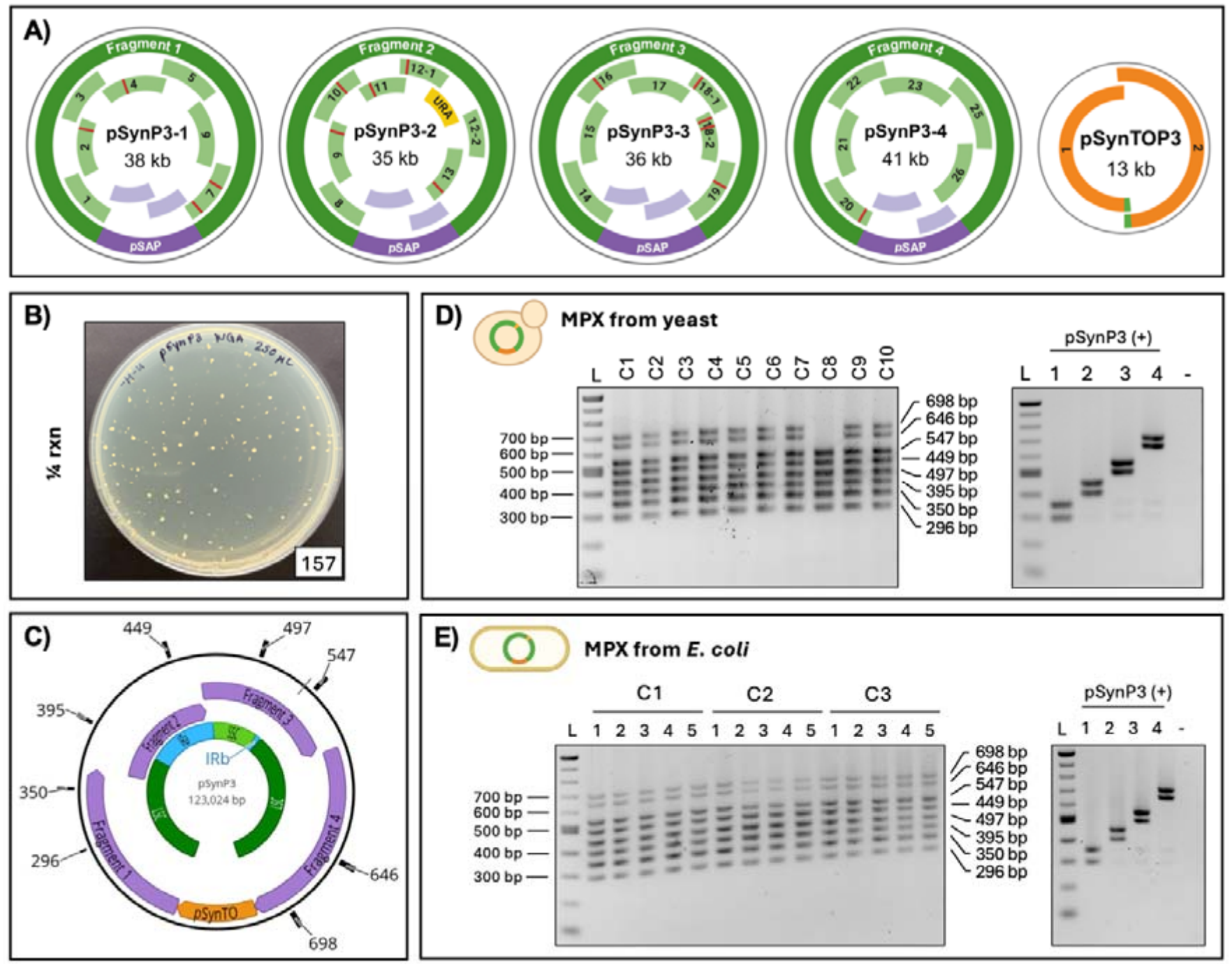
Pre-cloned design and construction of a recoded tobacco plastome, pSynP3, in yeast. **A)** The genome was segmented into four intermediary vectors (pSynP3-1 to pSynP3-4) and a destination vector (pSynTOP3) **B)** Transformation plate with single colonies recovered from one quarter of the pSynP3 assembly reaction on -HIS/-URA selection. **C)** Plasmid map displaying the expected sizes and distribution of the eight amplicons (two per chloroplast fragment) used for MPX screening. **D)** Gel electrophoresis of MPX products from yeast DNA extracted from the first 10 colonies, with nine screening positive. **E)** Gel electrophoresis of MPX screening for the first five *E. coli* transformants generated from the first three positive yeast colonies, demonstrating all clones contained the complete plastome. Intermediary vectors (pSyn1-4) and a no-template sample were included as controls in panels C) and D).

To further explore the flexibility of the cloning system, alternative combinations of pCC1BAC- and pBR322-based backbones were evaluated for the intermediary and destination vectors (Figure S7). The pBR322-based backbone contained the 1.7 kb NICEori-A2-A1 sequence^20^, and was used to construct episomal vectors for both the intermediary vectors and destination vectors by incorporating *CEN6-ARS4-TRP1* or *CEN6-ARS4-HIS3*, respectively. The four plastome fragments were cloned as intermediary episomal vectors, and yeast colonies were recovered. However, subsequent transformation of pooled DNA into *E. coli* did not produce any transformants. Another possible configuration, combining pCC1BAC-based intermediary vectors with a pBR322-based destination vector (pSynTOriA), was then evaluated. This required two additional intermediary vectors for terminal Fragments 1 and 4 (pSynP3-1A and pSynP3-4A) with homology regions corresponding to pSynTOriA, while the internal intermediary vectors containing Fragments 2 and 3 (pSynP3-2 and pSynP3-3) were compatible with either destination vector. Whole-genome assembly using this combination yielded individual yeast colonies, and although five of the first ten screened positive by MPX, none of the plastomes were recovered following transformation into *E. coli* (Figure S8).

## DISCUSSION

In this study we evaluated several strategies for capturing and assembling complete plastomes, establishing that the pre-cloned assembly approach developed for the *P. tricornutum* plastome^26^ could be transferred to higher plants without compromising efficiency. Initial attempts to capture the native *S. tuberosum* plastome using TAR cloning were unsuccessful. One possible explanation is the structural complexity of plastid DNA, which exists predominantly as linear, branched, and concatemeric molecules rather than intact genome-sized circles ^41–43^. Consequently, the availability of intact, full-length molecules for capture may have been limited, particularly if DNA integrity was compromised during isolation. Direct PCR-based assembly of the synthetic *N. tabacum* plastome was also inefficient, potentially reflecting the challenges of assembling 28 fragments simultaneously. Although yeast has demonstrated the capacity to assemble large DNA molecules from numerous overlapping fragments, increasing fragment number can reduce both transformation efficiency and assembly fidelity^2,44^. In contrast, adapting the pre-cloned strategy enabled both the native *S. tuberosum* and synthetic *N. tabacum* plastomes to be assembled from four fragments with 90–100% efficiency. Furthermore, the *S. tuberosum* plastome was stably maintained in *E. coli* for at least 60 generations without loss of construct integrity and could be induced to high copy number to allow for increased DNA yield. Together, these findings establish a reliable framework for the construction, propagation, and further engineering of synthetic plastomes.

A defining feature of both designs was the deletion of one IR copy, which removed roughly 25 kb of repeated sequence, shrinking the plastome by about 16%. This reduction provides additional genomic capacity for incorporating larger genetic modules to support diverse applications in future design iterations^40^. Nitrogen fixation represents a particularly compelling objective, as engineering this complex process requires the coordinated expression of numerous genes and their functional compartmentalization within a suitable cellular environment. However, IR deletion also has implications for plastome recombination. Although removal of one IR copy eliminates canonical intramolecular flip-flop recombination^40^, the remaining IR retains homology with both IR copies in resident native plastomes. Consequently, intermolecular recombination between synthetic and native plastomes may remain possible, potentially generating hybrid molecules that compromise the intended genome architecture during heteroplasmy^12^. Further investigation of the long-term consequences of IR deletion for genome stability and recombination *in planta* will help inform future iterations of synthetic plastome design.

Beyond plastome architecture, the genomic context of construct integration represents another important design consideration. The two designs incorporated their respective constructs at different intergenic regions, with pStpCp1.0 positioned between *ycf4* and *cemA*, and pSynP3 between *trnfM* and *trnG*. The latter site has been used in previous plastome engineering studies, with Ghandour et al. reporting no significant changes in transcript accumulation or ribosome coverage following integration^45^. In contrast, the effects of insertion at the *ycf4–cemA* intergenic region in pStpCp1.0 are less certain, as this site lies within the *psaI–ycf4–cemA–petA* polycistronic transcription unit^46^. Insertion of the approximately 11 kb construct could disrupt native transcript organization and downstream gene expression, particularly affecting *cemA* and *petA*, which encode proteins involved in photosynthetic activity^45^. Integration sites outside native transcriptional units should therefore be prioritized to minimize interference with endogenous gene expression. Additionally, both constructs retain bacterial and yeast propagation elements that are not required for plastome function. Their removal prior to plastome delivery could minimize extraneous DNA and, where these sequences interrupt native genomic regions, restore the intended plastome architecture. Developing strategies for precise backbone excision without introducing additional recombination sites would therefore be an important consideration in refining the pre-cloned assembly approach. Together, these concerns underscore the need to account for both the biological context of plastome integration and the retention of non-plastid sequences in the final construct.

Backbone choice also proved important for cloning. A pCC1BAC-derived backbone, which permits low-copy maintenance with inducible copy number supported assembly, whereas replacing it with a high-copy backbone yielded neither intermediates nor complete genomes when recovered in *E. coli*. Arabinose-induced trfA expression raises plasmid dosage from single-copy to 10-20 copies in *E. coli* Epi300, and resulted in a modest reduction in growth, consistent with the pattern reported for the *P. tricornutum* synthetic plastome^26^. We suspect that plastid DNA is tolerated at single copy but burdensome at high dosage, as plastid sequences contain regions that function as prokaryotic promoters in *E. coli*^47,48^. The complete plastomes were not toxic to *E. coli*, but one intermediate vector carrying one of the chloroplast fragments caused a notable growth defect, suggesting that a specific element within it is burdensome. Notably, most mutations detected in the constructs arose from PCR amplification during construction of the intermediate vectors rather than from whole-genome assembly or propagation, indicating that the workflow is not itself a source of instability and that the principal source of error can be addressed through several refinements. Partitioning the genome into eight fragments rather than four, as demonstrated in the design for the *P. tricornutum* plastome^26^, would increase flexibility by streamlining the assembly, repair, and modification of individual fragments, whether to address sequence errors or incorporate additional genetic elements. This would enable the use of shorter amplicons and fewer amplification cycles, both of which could reduce the accumulation of polymerase-introduced mutations and improve the sequence fidelity. Together, these changes would make correcting mutations in coding sequences and other functionally important regions more tractable, an important step before the plastomes are used for downstream testing in plant hosts.

Delivery to plants is the principal outstanding challenge. Biolistic delivery of BAC-based vectors has enabled the integration of 23–50 kb DNA fragments into the tobacco plastome^22^, supporting the feasibility of delivering the intermediary vectors described here. However, the complete plastomes are approximately three times larger, raising questions about the efficiency and integrity of their delivery. Biolistic transformation of the rice nuclear genome has been reported using BACs carrying inserts of 67–158 kb^49^, revealing that substantially larger DNA molecules can be introduced into plant cells. However, the structural integrity of these inserts following integration was not fully elucidated. Thus, biolistic transformation of the complete plastomes may be feasible, although whether intact molecules can be recovered remains uncertain. Furthermore, increasing DNA construct size is likely to reduce transformation efficiency, potentially limiting the recovery of successful delivery events. Alternative biological delivery mechanisms may offer advantages for transferring large DNA molecules while preserving their structural integrity. The destination vectors that captured the complete plastomes described here carry an *oriT* sequence, enabling conjugative transfer from *E. coli*. Conjugation has been used to deliver plasmids into diatom nuclei^50^, although, its application to plastid transformation has not yet been established. Cell fusion presents another potential route, having been demonstrated to transfer entire bacterial genomes into yeast^51^. However, neither approach inherently addresses the challenge of trafficking large DNA across the double-membrane plastid envelope. Interestingly, grafting experiments have demonstrated the movement of entire plastid genomes between plant cells^52,53^, suggesting that plant cells can accommodate the intercellular transfer of large organellar DNA molecules. Although this process does not provide a directly transferable delivery strategy, it offers an alternative biological precedent for plastome transfer that may warrant further investigation.

With a robust platform for building plant plastomes in hand, future work will focus on refining genome architecture and addressing potential limitations in genome stability and function. This will include addressing mutations that affect gene expression, incorporating mechanisms for curing backbone sequences, and exploring the potential for expanded trait engineering afforded by IR deletion. Additionally, the implications of altered recombination dynamics for the establishment and maintenance of engineered plastomes will need to be investigated, particularly with respect to preserving engineered sequences in heteroplasmic populations and ultimately devising strategies to achieve homoplasmy. Beyond synthesis, delivery can be treated as a separate challenge, as demonstrated by bacterial genome transplantation^54^. Identifying a route for returning assembled genomes to plastids will therefore be a significant priority moving forward, bridging the gap between plastome construction and the creation of synthetic plants.

## MATERIALS AND METHODS

### Strains and growth conditions

*S. cerevisiae* strain VL6-48 (ATCC MYA-3666; genotype: MATα his3-Δ200 trp1-Δ1 ura3-52 lys2 ade2-1 met14 cir^0^) was used for all cloning experiments. Wildtype was grown in rich 2x YPAD media (40 g L^-1^ peptone, 40 g L^-1^ D-glucose, 20 g L^-1^ yeast extract, and 160 mg of adenine hemisulfate). Transformants were grown in minimal synthetic defined (SD) amino acid dropout media (TakaraBio) supplemented with 80 mg L^-1^ of adenine hemisulfate lacking either histidine, tryptophan or histidine and uracil. SD selection media used after yeast transformation were all supplemented with 1 M D-sorbitol. Yeast was grown at 30°C. Liquid cultures were agitated at 225 rpm on an orbital shaker, while solid cultures were propagated on agar plates containing 1.5% (w/v) agar for rich media or 2% (w/v) agar for SD media. Media was supplemented with ampicillin (100 μg mL^-1^) to prevent bacterial contamination.

*E. coli* strain Epi300 (LGC BioSearch Technologies Cat #: EC300110; genotype F′ λ- mcrA Δ(mrr-hsdRMS-mcrBC) 80dlacZΔM15 Δ(lac)X74 recA1 endA1 araD139 Δ(ara, leu)7697 galU galK rpsL (StrR) nupG trfA dhfr) was grown in Luria Broth (LB Miller; 10 g L^-1^ tryptone, 10 g L^-1^ sodium chloride, 5 g L^-1^ yeast extract) liquid or on 1.5% agar (w/v) at 37°C. Media was supplemented with chloramphenicol (15 μg mL^-1^) for plasmid selection. To induce vector copy number, L-(+)-arabinose (100 μg mL^-1^) was supplemented to liquid cultures for 12-16 hours.

*S. tuberosum* L. cv. Desirée (Wisconsin Seed Potato Certification Program; Accession: DQ386163) plants were maintained *in vitro* in Magenta culture boxes. Propagation medium was composed of 4.33 g L⁻¹ Murashige and Skoog (MS) basal salts supplemented with vitamins, 25 g L⁻¹ sucrose, 100 mg L⁻¹ myo-inositol, 170 mg L⁻¹ sodium phosphate monobasic, 440 mg L⁻¹ calcium chloride dihydrate, and 0.8% (w/v) agar A (pH 5.8). Plants were grown at 24°C under a 16 h light/8 h dark photoperiod, with a light intensity of 80 µmol photons m⁻² s⁻¹ and 70% relative humidity.

### DNA isolation

#### E. coli DNA extraction

To isolate vectors from *E. coli*, the Monarch Spin Plasmid Miniprep Kit (New England Biolabs Ltd., Cat #: T1110) was used. All liquid cultures were inoculated from a single colony, supplemented with L-(+)-arabinose (100 μg/mL) to induce high-copy number plasmid replication, and grown to saturation (approximately 16 hours). For plasmids within the manufacturer-specified size range (≤ 25 kb), the standard protocol was followed with 3-5 mL of culture. For larger plasmids (> 25 kb) the following modifications were made to increase DNA yield. For each sample, 40 mL of culture was harvested, and the resulting pellet was resuspended in 3 mL of B1 solution containing RNase A. The cell suspension was aliquoted into Eppendorf tubes and the 1:1:2 buffer ratio of B1, B2, and B3 was maintained during lysis. The supernatant from all the reactions were consecutively loaded onto two spin columns, and the volumes of the buffers used in the successive wash steps were doubled. An additional centrifugation step was performed to remove residual buffer from the columns. After column was transferred from the collection tube to an Eppendorf tube, a 25-30 μL aliquot of water pre-equilibrated to 37°C was placed on the column membrane before being incubated in a heat block at 37°C for 5-10 minutes. DNA was eluted by centrifugation at 18,000 *x g* for two minutes. The eluates were pooled for a final volume of 50-60 μL.

#### Yeast DNA extraction

DNA was isolated from *S. cerevisiae* using a modified alkaline lysis protocol. Single colonies were passaged twice on the appropriate selective plates containing 2% agar (w/v) before inoculation into 5 mL of liquid dropout medium. Cultures were incubated for 36-48 hours with orbital shaking. Pooled colonies were collected from the liquid media above each assembly plate after 4-5 days of growth and transferred to a falcon tube by pipetting. The yeast was centrifuged at 3000 *x g* for 10 minutes, and the supernatant was discarded. For each sample, the pellet was resuspended in a mixture containing 242.5 μL of Qiagen P1 buffer (50 mM Tris·Cl, pH 8.0, 10 mM EDTA, 100 µg/ml RNase A), 5 μL of zymolyase-20T solution (10 mg mL^-1^ zymolyase, 50 mM Tris-HCl, 25% (v/v) glycerol), and 2.5 μL of 1.4 M 2-mercaptoethanol. The resuspension was transferred to Eppendorf tube and incubated at 37°C for 45 minutes. Subsequently, a 250 μL aliquot of Qiagen P2 lysis buffer (200 mM NaOH, 1% (w/v) SDS) was added to the tubes and inverted 6-8 times to mix. Following the addition of 250 μL aliquot of Qiagen P3 neutralization buffer (3.0 M potassium acetate, pH 5.5) tubes were inverted another 6-8 times and were centrifuged at 16,000 *x g* for 10 minutes. The supernatant was transferred to a fresh Eppendorf tube, mixed with 750 μL of ice-cold isopropanol and centrifuged using the same conditions to pellet the DNA. The supernatant was discarded, and the pellet was washed in 750 μL of ice-cold 70% (v/v) ethanol. After a final centrifugation step, the ethanol was removed, and the pellet was allowed to dry. DNA was resuspended in 30 μL of ddH_2_O by incubation in a heat block at 37°C for 15 minutes.

#### Potato DNA extraction

Isolated ptDNA from *S. tuberosum* was obtained using a modified protocol adapted from Liu et al.^55^. Approximately 5 g of fresh leaves were cut into 0.5–1 mm strips and incubated in 100 mL of enzyme solution containing 2% (w/v) cellulase, 1% (w/v) pectinase, 0.6 M mannitol, 20 mM KCl, 20 mM MES (pH 5.7), 10 mM CaCl₂, 0.5% (w/v) BSA, and 1 mM DTT. Leaf tissues were digested at 26°C in the dark for at least 4 h with shaking at 60 rpm. The suspension was filtered through a 70-µm cell strainer to remove undigested tissue and diluted 1:1 with ice-cold extraction buffer (0.3 M sorbitol, 1 mM MgCl₂·6H₂O, 2 mM EDTA·2Na, and 0.04% β-mercaptoethanol). The mixture was incubated on ice for 15 min with gentle inversion every 5 min, followed by centrifugation at 500 × g for 15 min at 4°C. The supernatant was carefully collected and centrifuged at 3,000 × g for 20 min at 4°C to recover the crude chloroplast pellet.

For chloroplast purification, the pellet was resuspended in 1 mL of wash buffer (0.3 M sorbitol, 1 mM MgCl₂·6H₂O, 2 mM EDTA·2Na, 0.1% (w/v) BSA, and 1 mM DTT). The suspension was layered onto 6 mL of 30% (v/v) Percoll prepared in wash buffer, and centrifuged at 3,000 × g for 20 min at 4°C. The intact chloroplast pellet was recovered from the bottom of the tube, washed twice with 5 mL of wash buffer by centrifugation under the same conditions.

To extract ptDNA from purified chloroplasts, the pellet was lysed in 5 mL of DNA extraction buffer (100 mM Tris-HCl, 25 mM EDTA, pH 8.0, 1.25 M NaCl, 2% SDS, and 10 mM DTT) supplemented with 20 µL proteinase K (20 mg/mL). Samples were incubated at 55°C for 3–5 h with gentle inversion every 15–20 min. Following incubation, an equal volume of phenol/chloroform/isoamyl alcohol (25:24:1, v/v/v) was added and the mixture was centrifuged at 14,000 × g for 10 min. To the recovered aqueous phase, an equal volume of chloroform/isoamyl alcohol (24:1, v/v) was added. Following centrifugation at 14,000 × g for 10 min, the aqueous phase was collected, and DNA was precipitated by adding sodium acetate (3 M) and chilled absolute ethanol. The mixture was incubated at −20°C for 1 h and centrifuged at 16,000 × g for 20 min at 4°C. The resulting DNA pellet was washed twice with 500 µL of cold 70% ethanol, with centrifugation at 16,000 × g for 10 min at 4°C after each wash. The pellet was air-dried and resuspended in 100 µL of sterile water.

### DNA synthesis

All synthetic *N. tabacum*-derived parts used for cloning were commercially synthesized and cloned by GeneArt (Thermo Fisher Scientific).

### DNA preparation for yeast transformation

#### PCR amplification of DNA fragments

Oligonucleotides were synthesized by Integrated DNA Technologies (IDT) and their sequences are provided in Supplementary Table 1. DNA fragments for plasmid assembly were amplified using PrimeSTAR GXL DNA polymerase (Takara Bio Inc., Cat #: R050A,), with 1 μL of diluted template DNA (1-10 ng/μL) per 25 μL reaction. PCR was performed using the manufacturers 3-step protocol consisting of 30 cycles of 98°C for 10 s, 58°C for 15 s, and 68°C for 1 min/kb, followed by a final extension at 68°C for 1 min/kb and an infinite hold at 12°C. When non-specific amplification products were observed, annealing temperature was increased to as high as 65°C. If necessary, PCR cleanup was performed using the Monarch Spin PCR & DNA Cleanup Kit (New England Biolabs Ltd., Cat #: T1130). A 1 μL aliquot of each reaction was analyzed by electrophoresis on a 1% (w/v) agarose gel alongside 2 μL of a 1 kb Plus ladder (New England Biolabs Ltd., Cat #: N3200). DNA bands were visualized by staining in ethidium bromide.

#### HiFi assembly to domesticate recoded parts

Primers were designed to remove internal SapI sites in recoded fragments through mutagenesis while conserving coding sequence. PCRs were conducted with PrimeSTAR GXL Premix (Takara Cat #: R051B) on fragments with primers that include 20 nt of homology to either side of the HincII cleavage site in pUC19, or ≥20 nt of homology to the mutated SapI site in recoded fragments. Amplicons were subjected to electrophoresis on agarose gels and isolated with a QIAquick Gel Extraction Kit (Qiagen Cat #: 28706X4). NEBuilder HiFi DNA Assembly Master Mix (New England Biolabs Cat #: E2621X) was used for assembly with a HincII digested pUC19 (New England Biolabs Cat #: R0103S). One Shot TOP10 Chemically Competent *E. coli* (ThermoFisher Scientific Cat #: C404006) or MAX Efficiency Stbl2 Competent Cells (ThermoFisher Scientific Cat#: 10268019) were used for transformation and *E. coli* colonies were screened via colony PCR. Plasmids were isolated with a QIAprep Spin Miniprep Kit (Qiagen Cat #: 27106X4) and whole plasmid sequencing was performed by Eurofins Scientific using Oxford Nanopore long-read sequencing technology.

#### Preparation of equimolar DNA mixtures for cloning of TAR and intermediary vectors

For fragments amplified from template DNA containing the selection marker used for assembly, PCR products were treated with *DpnI* to digest residual methylated template DNA. To each 25 μL PCR reaction, 0.5 μL of *DpnI* (New England Biolabs Ltd., CAT #: R0176) was added, followed by incubation at 37°C for 1 hour and heat inactivation at 80°C for 20 minutes. Once all amplicons had been successfully generated and treated with *DpnI* where required, 1 μL of each fragment intended for assembly was loaded on a 1% (w/v) agarose gel. Band intensities were compared to estimate equimolar DNA ratios, which were used to calculate the volume of each fragment required for a final assembly mixture with a volume between 20-40 μL (Walker et al. 2025).

#### Digestion of ptDNA for TAR cloning

Purified ptDNA was digested with *SgrAI* (New England Biolabs Ltd., Cat #: R0603) prior to TAR cloning. Digestion was carried out in 20 µL reactions which contained 2.5 µg of ptDNA, 2 µL of CutSmart Buffer, and 2 µL of *SgrAI*. Mixtures were incubated at 37°C for 3 hours, followed by heat inactivation at 65°C for 20 min. Multiple digestion reactions were pooled, and 1 µL of the pooled product was analyzed by electrophoresis on a 0.5% (w/v) agarose gel to assess digestion. For each TAR cloning reaction, 2 µg of digested ptDNA was combined with the corresponding linearized PCR fragments.

#### Digestion of intermediary and destination vectors for whole-genome assembly

After isolating the constructs from *E. coli* as described above, the DNA concentration and purity was assessed using a DeNovix DS-11 spectrophotometer (DeNovix Inc.) by measuring absorbance at 260 nm and calculating the A60/A280 ratio. The concentrations of each sample were adjusted to approximately 200 ng/μL in ddH_2_O. Individual 10 μL restriction digest reaction were performed whereby 8 μL of DNA was mixed with 1 μL of the appropriate buffer and 1 μL of enzyme (Walker et al. 2024). Plasmid pSyn1 was digested with *BsmBI* (New England Biolabs Ltd., Cat #: R0739), whereas pSyn2, pSyn3, pSyn4 and pSynTO or pSynP3-1, pSynP3-2, pSynP3-3, pSynP3-4, and pSynTOP3 were digested with *SapI* (New England Biolabs Ltd., Cat #: R0569). For one-pot reactions, 8 μL of each vector, 5 μL of buffer and 5 μL of *SapI* in a single reaction. Reactions were incubated for 3 hours at 55°C for *BsmBI* or 37°C for *SapI*, followed by heat inactivation for 20 minutes at 80°C or 65°C, respectively. A 1 μL aliquot of each reaction was analyzed by electrophoresis on a 1% (w/v) agarose gel alongside 2 μL of the 1 kb Extend ladder (New England Biolabs Ltd., Cat #: N3239S) to confirm complete digestion. For yeast assembly, 5 μL of each restriction digest reaction was pooled in an Eppendorf tube to final volume of 25 μL.

### Homologous recombination-mediated DNA assembly in yeast

Yeast transformation was performed as described in Walker et al. (2025)^56^, with minor modifications to zymolyase treatment, recovery and plating. The zymolyase 20T solution was with mixed with 2-mercaptoethanol prior to being added to the yeast suspension. Following centrifugation and removal of the polyethylene glycol (PEG) solution, the yeast pellets were resuspended in 1 mL of SOS medium. After recovery, the assembly reactions were mixed into the appropriate molten SD dropout media (containing 1 M D-sorbitol) aliquots and poured on three or four separate plates with either 250 μL or 500 μL of the cell suspension. The intermediary vector assemblies were poured directly on an empty plate to generate a pool of colonies, while the whole-genome assemblies were poured on a 10 mL base layer of SD dropout media 2% (w/v) agar to generate single colonies.

### Screening assembled constructs

#### Multiplex PCR

Multiplex PCR (MPX) was performed to confirm presence of DNA fragments used for assembly, with primer sets targeting internal fragment sequences or homologous recombination (HR) junctions. Primer sequences and expected amplicon sizes are found in Supplementary Table 2. Reactions were performed in a final volume of 10 μL using the Qiagen Multiplex PCR Kit (Cat #: 206143), with components adjusted proportionally according to the manufacturer’s instructions. Template DNA from yeast samples was prepared by the modified alkaline lysis method described above and diluted 10-fold in ddH_2_O. For *E. coli* colony PCR, a P200 pipette tip of freshly streaked cells was resuspended in 100 μL of ddH_2_O and lysed at 95°C for 15 min. Positive controls contained DNA isolated at high copy number from *E. coli* and diluted 100 x in ddH_2_O. both sample types, 1 uL of the preparation was used as template for each MPX reaction. Thermocycling conditions consisted of an initial activation step at 95°C for 15 min, followed by 30 cycles of 94°C for 30 s, 58°C for 90 s, 72°C for 90 s with a final extension at 72°C for 10 min and an infinite hold at 12°C. A 1 μL aliquot of each reaction was analyzed by electrophoresis on a 2% (w/v) agarose gel alongside 2 μL of a 1 kb Plus ladder (New England Biolabs Ltd., Cat #: N3200). DNA bands were visualized by ethidium bromide staining.

#### Transformation of plasmid DNA to E. coli

TransforMax Epi300 Electrocompetent cells (LGC BioSearch Technologies Cat #: EC300110) were thawed on ice for approximately 10 minutes and diluted either 5-fold or 2-fold in 10% glycerol. In an Eppendorf tube, 1 μL of DNA isolated from yeast, as described above, was added to an aliquot of 25 μL of competent cells. The mixture was gently pipetted and transferred to a pre-chilled 2 mm pathlength electrocuvette, Electroporation was performed using the BioRad Gene Pulser Xcell system at 2.5 kV, 25 μF capacitance, and 200 Ω resistance, yielding a time constant between 5.0–5.2 ms. The cells were immediately resuspended in 1 mL of SOC medium, transferred back to the Eppendorf tube, and recovered for 1 hour at 37°C with orbital shaking. Following recovery, the cells were centrifuged at 4000 *x g* for 2 min, the supernatant was discarded, and the pellet was resuspended in either 250 or 500 μL of LB. The entire reaction or half the reaction was spread on LB agar (1.5% w/v) supplemented with chloramphenicol (15 μg mL^-1^). Plates were incubated at 37°C for 16-20 hours, after which individual colonies were selected.

#### Sequencing and alignment for mutational analysis

Whole plasmid sequencing was performed by Flow Genomics Inc. using Oxford Nanopore long-read sequencing technology. DNA samples were prepared according to the company’s guidelines, and the sequencing reads were assembled into a single contig by the sequencing provider. Sequenced clones were aligned to the respective reference sequence using the MAFFT alignment plugin (version 7.490, Katoh and Standley 2013) in Geneious Prime (version 2025.2.2; https://www.geneious.com) with the default parameters (algorithm: Auto; scoring matrix: 200PAM/k = 2; gap open penalty: 1.53; offset value: 0.123). The aligned sequences were examined for presence of mutations relative to the reference sequences. All sequences are provided in the Supplementary Information.

#### Plasmid stability assays in E. coli

The plasmid stability assays were conducted as described in Cochrane et al. (2020). Two *E. coli* strains derived from independent yeast colonies for each whole-genome assembly (pStCp1.0-1 C1-1, pStCp1.0-1 C2-1, pStCp1.0-2 C2-1, pStCp1.0-2 C3-2) were serially passaged for at least 60 generations. At both time points (G0 and G60), cultures were adjusted to an OD_600_ of 0.1, was diluted 1000-fold and 50 uL was spread on LB 1.5% (w/v) agar supplemented with chloramphenicol (15 μg mL^-1^). Plates were incubated at 37°C for 16-18 hours, after which 15 randomly selected colonies and restreaked on the same selective medium and incubated under the same growth conditions. Cells were subsequently lysed, and multiplex PCR was performed as described above.

#### Growth assays in E. coli

The 96-well microplate growth assays were conducted as described in Walker et al. (2024). For the intermediary vector analysis, five technical replicates were evaluated for pSyn1, pSyn2, pSyn3, pSyn4 and pSynTO. For the whole plastome analysis, six technical replicates were evaluated for each of the four strains described in the section above, and the empty destination vector, pSynTO, as a control. Growth measurements were plotted in RStudio, where the maximum specific growth rate, doubling time and standard deviation across technical replicates were calculated.

Qualitative growth was examined by spotting 3.5 uL of 10-fold serial dilutions for each strain onto LB 1.5% (w/v) agar plates containing chloramphenicol (15 μg mL^-1^) or chloramphenicol (15 μg mL^-1^) and arabinose (100 μg mL^-1^). Dilutions were prepared from the same cultures adjusted to OD_600_ of 0.1 for the 96-well plate assays, with the appropriate supplements maintained in the respective diluents. After spots had dried, plates were incubated at 37°C for 16-18 hours before imaging.

## ACKNOWLEDGEMENTS

This work was funded by the Advanced Research + Invention Agency (ARIA) through project codes PR-SYPL-00153 and PR-SYPL-00162, awarded to B.J.K and S.C.L, respectively. Funding was also provided by Natural Sciences and Engineering Research Council of Canada (NSERC) through project code RGPIN-2025-05428 awarded to B.J.K. J.S.M is also supported from the Western Postdoctoral Fellowship at Western University. Additionally, funding from the Medical Research Council (MRC) with grant MC_UP_1201/34 was awarded to W.E.R. Schematic images were created in https://BioRender.com.

## AUTHOR CONTRIBUTIONS

**Conceptualization:** JSM, EJW, ACP, BJK, SCL.

**Data curation:** JSM, EJW, RYLFM, WER.

**Formal analysis:** JSM, RYLFM, WER.

**Funding acquisition:** WER, BJK, SCL.

**Investigation:** JSM, EJW, VN, RYLFM, WER.

**Methodology:** JSM, EJW.

**Project administration:** WER, ACP, BJK, SCL.

**Resources:** WER, BJK, SCL.

**Supervision:** WER, BJK, SCL.

**Validation:** JSM, EJW, VN.

**Visualization:** JSM.

**Writing:** JSM.

**Writing – review & editing:** JSM, EJW, MST, WER, ACP, BJK, SCL.

