## Supplementary file for "Robust assembly of plant plastomes in yeast for synthetic biology"

*Corresponding authors, Bogumil J. Karas, [bkaras@uwo.ca](mailto:bkaras@uwo.ca); Scott C. Lenaghan, [slenagha@utk.edu](mailto:slenagha@utk.edu)

**Supplementary Table 1. Coordinates and lengths of the four chloroplast fragments relative to the native *S. tuberosum* plastome.**

| **Fragment** | **Native genome coordinates** | **Content** | **Length (bp)** |
| --- | --- | --- | --- |
| 1 | 62,526 – 102,556 | LSC, IRb | 40,031 |
| 2 | 102,486 – 129,703; 1 – 42 | IRb, SSC | 27,218 |
| 3 | 129,664 – 129,703; 1 – 30,976 | LSC | 31,016 |
| URA | 8,707-8,708 | URA3 | 1,308 |
| 4 | 30,911 – 62,525 | LSC | 31,615 |
| pSynTO | 62,525 – 62,526 | Vector | 12,825 |

**Supplementary Table 2. List of oligonucleotides for DNA assembly used in this study.**

| **Name** | **Sequence** | **Description** |
| --- | --- | --- |
| BK3947_F | CAGTATAAGTGAACTAGATAAAAGGGAATCCTGGTTGCCCTCGCCGCTGGGCTGGCGGCC | pTAR1 BB-1 F |
| BK3947_R | AGATTCATACTAGAACCACGATGATTCAATGGGCTTCGCCCTGTCGCTCGACTGCGGCGA | pTAR1 BB-2 R |
| BK3948_F | TCGCCGCAGTCGAGCGACAGGGCGAAGCCCattgaatcatcgtggttctagtatgaatct | *S. tuberosum* petB F |
| BK3949_R | GGCCGCCAGCCCAGCGGCGAGGGCAACCAGGATTCCCTTTTATCTAGTTCACTTATACTG | *S. tuberosum* petB R |
| BK4030_F | ACGTAAGATCCAGTATAAGTGAACTAGATAAAAGGGAATCCTGGTTGCCCTCGCCGCTGG | pTAR3 BB-1 F |
| BK4030_R | AGAATATCTTCCACTACTGCCATCTGGATCGCTTGCCCCCTAGAGTCTTTTACATCTTCG | pTAR3 BB-1 R |
| BK4031_F | TTTTGTTTTCCGAAGATGTAAAAGACTCTAGGGGGCAAGCGATCCAGATGGCAGTAGTGG | pTAR3 BB-2 F |
| BK4031_R | TTAAAACCTCAGATTCATACTAGAACCACGATGATTCAATGGGCTTCGCCCTGTCGCTCG | pTAR3 BB-2 R |
| BK4032_R | TAGAGCAAGGTAAAAGGTAGTATTTGTTGGCGATCGGTGAGATACACACGAAATACATGC | *S. tuberosum* petB 1/2 R |
| BK4034_F | ATTCCATCATTAAAAGATACGAGGCGCGTGTAAGTTACAGGGCGGATTTAAAAAACCTCG | *S. tuberosum* petB 2/2 F |
| BK4033_F | CCTAATGATGATCCTGCATGTATTTCGTGTGTATCTCACCGATCGCCAACAAATACTACC | ARS4 F |
| BK4033_R | TGTAACCCAAGTCAATTCGCGAGGTTTTTTAAATCCGCCCTGTAACTTACACGCGCCTCG | ARS4 R |
| BK3955_F | GGCGGATTTAAAAAACCTCGCGAATTGACTTGGGTTACAGGTGTGGTTCTGGCTGTATTA | pTAR linearization F |
| BK3955_R | GGTGAGATACACACGAAATACATGCAGGATCATCATTAGGACCATCATACTTGCCGACCA | pTAR linearization R |
| BK3902_F | CAAAACTGGTGAAACTCACCCAGGGATTGGCTGA**c**ACGAAAAACATATTCTCAATAAACC | pBSM B-1 F |
| BK3902_R | CTGTTGATACCGGGAAGCCCTGGGCCAACTTTTGGCGAAAATGAG**t**CGTTGATCGGCACG | pBSM B-1 R |
| BK3903_F | TGGAACCTCTTACGTGCCGATCAACG**a**CTCATTTTCGCCAAAAGTTGGCCCAGGGCTTCC | pBSM B-2 F |
| BK3903_R | GTAACGCTCTATGATCCAGTCGATTTTCAGAGA**a**ACGATGCCTGAGCCATCCGGCTTACG | pBSM B-2 R |
| BK3904_F | GTATCGTAAGCCGGATGGCTCAGGCATCGT**t**TCTCTGAAAATCGACTGGATCATAGAGCG | pBSM B-3 F / BB-2 F |
| BK3904_R | TGTCCCACCTGCTTCTGAAT | pBSM B-3 R / BB-1 R |
| BK3905_F | ATGGAGATGAGTCGTGGCAA | pBSM B-4 F |
| BK3905_R | CCTAAAGGGTTTATTGAGAATATGTTTTTCGT**g**TCAGCCAATCCCTGGGTGAGTTTCACC | pBSM B-4 R |
| BK3906_F | caaaggagttctttcgTGAAGAGCGCTCTTCAaatcagtgaaattttttcgaaatattggATCTTCCGCTGCATAACCCT | pSynTO TO-1 F |
| BK3906_R | CAATCCCGCAGTCTTCAGTG | pSynTO TO-1 R |
| BK3907_F | GAGCACTCGATCTTCCCAGA | pSynTO TO-2 F |
| BK3907_R | aaaaatttcactgattTGAAGAGCGCTCTTCAcgaaagaactcctttgctatcaaaatatATCGATGGGCTTCGCCCTGT | pSynTO TO-2 R |
| BK3908_F | ACAGGGCGAAGCCCATCGATatattttgatagcaaaggagttctttcgActcaaaatctgaataatattcattacttaaa | pSyn1 F1-1 F |
| BK3908_R | atatatagctcgTagacgtagaacaaaaattcgtttatttgcatcaagctttcgaggggc | pSyn1 F1-1 R |
| BK3909_F | cgaaagcttgatgcaaataaacgaatttttgttctacgtctAcgagctatatatccccgt | pSyn1 F1-2 F |
| BK3909_R | tgcttgaatctcgagTcgttcttcgaaccaatcatatactttattgagataggcggaact | pSyn1 F1-2 R |
| BK3910_F | gttccgcctatctcaataaagtatatgattggttcgaagaacgActcgagattcaagcaa | pSyn1 F1-3 F |
| BK3910_R | tacaaatcagatcatgatatgatcaagtgctttctgggtcgtcAcagaccttctaattgg | pSyn1 F1-3 R |
| BK3911_F | tccaagcattttggagataaataccaattagaaggtctgTgacgacccagaaagcacttg | pSyn1 F1-4 F |
| BK3911_R | ttgcacgtgtcgaatggatc | pSyn1 F1-4 R |
| BK3912_F | ttggatagaagggaaagacaagt | pSyn1 F1-5 F |
| BK3912_R | ccatatcacatcccggatctgatgaaataggatgaattga**A**acggtattttgtaaatacg | pSyn1 F1-5 R |
| BK3913_F | tatttacaaaataccgt**T**tcaattcatcctatttcatcagatccgggatgtgatatggtt | pSyn1 F1-6 F |
| BK3913_R | ggtcttcctccactagcagg | pSyn1 F1-6 R |
| BK3914_F | cgtgaggggttatttcttggt | pSyn1 F1-7 F |
| BK3914_R | ctactggggtatctaatcccattcgctcccctagctttcg**A**ctctcagtgtcagtgtcgg | pSyn1 F1-7 R |
| BK3915_F | cgaaagctaggggagcgaatgggattagataccccagtagtgagacgctggttgccctcgccgctgggctggcggccgtc | pSyn1 BB1-1 F |
| BK3988_R | ctcctttgctatcaaaatatatcgatgggcttcgccctgttgagacggggcttcgccctgtcgctcg | pSyn1 BB1-2 R |
| BK3916_F | actctgctgggccgacactgacactgagag**T**cgaaagctaggggagcgaatgggattaga | pSyn2 F2-1 F |
| BK3916_R | tactacagccccaggtggcgaagTgccgacatcgaggtgccaaaccttcccgtcgatgtg | pSyn2 F2-1 R |
| BK3917_F | atcgacgggaaggtttggcacctcgatgtcggc**A**cttcgccacctggggctgtagtatgt | pSyn2 F2-2 F |
| BK3917_R | tatcatcatacttacgtgcattattaaccactcagattgaag**T**gcaggtactaatattcc | pSyn2 F2-2 R |
| BK3918_F | aatacaccaatctggaatattagtacctgc**A**cttcaatctgagtggttaataatgcacgt | pSyn2 F2-3 F |
| BK3918_R | atgagtggatggttaggaagac | pSyn2 F2-3 R |
| BK3919_F | tcagaatcatggggagtacttct | pSyn2 F2-4 F |
| BK3919_R | ccgtcgttcgcccataattcataaatatgagatattagacagttctggtttcaaaaacctcttgtgagtcttcttttcga | pSyn2 F2-4 R |
| BK3920_F | gtctaatatctcatatttatgaattatgggcgaacgacggggaagagcctggttgccctcgccgctgggctggcggccgt | pSyn2 BB2-1 F |
| BK3989_R | gactctcagtgtcagtgtcggcccagcagagtggaagagcgggcttcgccctgtcgctcg | pSyn2 BB2-2 R |
| BK3921_F | aatcgaaaagaagactcacaagaggtttttgaaaccagaactgtctaatatctcatatttatgaattatgggcgaacgac | pSyn3 F3-1 F |
| BK3921_R | gatggcggacgcgatggatatgttctgccaagggcgcgcccccttcctttactttagataaagagataaaagataaagag | pSyn3 F3-1 R |
| BK3922_F | ctctttatcttttatctctttatctaaagtaaaggaagggggcgcgcccttggcagaacatatccatcgcgtccgccatc | pSyn3 F3-URA F |
| BK3922_R | ggtcttctttatttttcttgagattcttggctct**a**ctgagggcgcgcctcaacgacaggagcacgatcatgcgcacccgt | pSyn3 F3-URA R |
| BK3923_F | acgggtgcgcatgatcgtgctcctgtcgttgaggcgcgccctcag**t**agagccaagaatctcaagaaaaataaagaagacc | pSyn3 F3-2 F |
| BK3923_R | cttaaacaatcccaatcagctcctctcacggtagaaga**A**cagataatgactatttatacc | pSyn3 F3-2 R |
| BK3924_F | ccgtttgttccggtataaatagtcattatctg**T**tcttctaccgtgagaggagctgattgg | pSyn3 F3-3 F |
| BK3924_R | ttcagtagagtgggctgcaa | pSyn3 F3-3 R |
| BK3925_F | gctgcatctcttttcgggag | pSyn3 F3-4 F |
| BK3925_R | tgttacacaacaaccccttagagg**G**agagccaaacaggggggacagcgggtaggagaaat | pSyn3 F3-4 R |
| BK3926_F | ccccctgtttggctct**C**cctctaaggggttgttgtgtaacaagcgcataatgtccactgg | pSyn3 F3-5 F |
| BK3926_R | tttgtttgggtttgtaactatgtgaccactggaagtggaag**C**gctatttgatgagacttc | pSyn3 F3-5 R |
| BK3927_F | ttccacttccagtggtcacatagttacaaacccaaacaaaggaagagcctggttgccctcgccgctgggctggcggccgt | pSyn3 BB3-1 F |
| BK3990_R | tcaaaaacctcttgtgagtcttcttttcgattggaagagcGGGCTTCGCCCTGTCGCTCG | pSyn3 BB3-2 R |
| BK3928_F | tctgatgaagtctcatcaaatagc**G**cttccacttccagtggtcacatagttacaaaccca | pSyn4 F4-1 F |
| BK3928_R | ggggtggaaggcaaaagaaa | pSyn4 F4-1 R |
| BK3929_F | atccgcccaagatccaagat | pSyn4 F4-2 F |
| BK3929_R | aattagcgaggttttgggcc | pSyn4 F4-2 R |
| BK3930_F | gggaactatctcggtttcataga | pSyn4 F4-3 F |
| BK3930_R | acgagaatagaggatgatgtggatcaaccaga**G**gagctatgcataaaagtatttgcctcc | pSyn4 F4-3 R |
| BK3931_F | ggaattctaggattcctcctggaggcaaatacttttatgcatagctc**C**tctggttgatcc | pSyn4 F4-4 F |
| BK3931_R | ctcgacatgaattccgcgtt | pSyn4 F4-4 R |
| BK3932_F | aatcaaaattgggttgcgct | pSyn4 F4-5 F |
| BK3932_R | AGGGTTATGCAGCGGAAGATccaatatttcgaaaaaatttcactgattacccatagtcaggaatagaataattgagggaa | pSyn4 F4-5 R |
| BK3933_F | ctgactatgggtaatcagtgaaattttttcgaaatattggATCTTCCGCTGCATAACCCTggaagagcCTGGTTGCCCTC | pSyn4 BB4-1 F |
| BK3991_R | gtggaagCgctatttgatgagacttcatcagaggaagagcGGGCTTCGCCCTGTCGCTCG | pSyn4 BB4-2 R |
| 2627 | CCCGGGGATCCTCTAGAGTCaatctcatcggttttttacttcg | P2 SapI F1 F |
| 2628 | ctggaagtggaaCagctatttgatg | P2 SapI F1 R |
| 2629 | catcaaatagctGttccacttccag | P2 SapI F2 F |
| 2630 | AGCTTGCATGCCTGCAGGTCcgggcattcccggccca | P2 SapI F2 R |
| 2631 | CCCGGGGATCCTCTAGAGTCattccgctgagtagaattcg | P4 SapI F1 F |
| 2632 | ccccttagaggacgagccaaacagg | P4 SapI F1 R |
| 2633 | cctgtttggctcgtcctctaagggg | P4 SapI F2 F |
| 2634 | AGCTTGCATGCCTGCAGGTCattggtcattggggatctct | P4 SapI F2 R |
| 2635 | CCCGGGGATCCTCTAGAGTCaactcttagtagaaaagaatttatgaaaattct | P7 SapI F1 F |
| 2636 | atattcttggctGttctgagccctt | P7 SapI F1 R |
| 2637 | aagggctcagaaCagccaagaatat | P7 SapI F2 F |
| 2638 | cACCgtagaagaAcagataatgact | P7 SapI F2 R |
| 2639 | agtcattatctgTtcttctacGGTg | P7 SapI F3 F |
| 2640 | AGCTTGCATGCCTGCAGGTCggaactctgaatagttgtttgaac | P7 SapI F3 R |
| 2641 | CCCGGGGATCCTCTAGAGTCtgattcctcctaaattgcattgat | P9v2 SapI F1 F |
| 2642 | aataagaaagaaCagctatattcga | P9v2 SapI F1 R |
| 2643 | tcgaatatagctGttctttcttatt | P9v2 SapI F2 F |
| 2644 | AGCTTGCATGCCTGCAGGTCatcgttgcaattgatgttcga | P9v2 SapI F2 R |
| 2645 | CCCGGGGATCCTCTAGAGTCccgggaaacaaagagaagatg | P10 SapI F1 F |
| 2646 | ttcggagcagaaAagccgttttcaa | P10 SapI F1 R |
| 2647 | ttgaaaacggctTttctgctccgaa | P10 SapI F2 F |
| 2648 | AGCTTGCATGCCTGCAGGTCttatgagttgggcgctttaac | P10 SapI F2 R |
| 2649 | CCCGGGGATCCTCTAGAGTCtccatgaacaggatctatacatctc | P11 SapI F1 F |
| 2650 | tagatccgctctAcatagacaaact | P11 SapI F1 R |
| 2651 | agtttgtctatgTagagcggatcta | P11 SapI F2 F |
| 2652 | AGCTTGCATGCCTGCAGGTCtccgaagaaatgattcatcgaaa | P11 SapI F2 R |
| 2653 | CCCGGGGATCCTCTAGAGTCttcaccgtcgagaaaggaa | P12 SapI F1 F |
| 2654 | aggacagccccgGagagcgggggat | P12 SapI F1 R |
| 2655 | atcccccgctctCcggggctgtcct | P12 SapI F2 F |
| 2656 | AGCTTGCATGCCTGCAGGTCttaagaaagtccccgagagg | P12 SapI F2 R |
| 2657 | CCCGGGGATCCTCTAGAGTCagggagggcagagcttt | P13 SapI F1 F |
| 2658 | tcgatgtcggctGttcgccacctgg | P13 SapI F1 R |
| 2659 | ccaggtggcgaaCagccgacatcga | P13 SapI F2 F |
| 2660 | AGCTTGCATGCCTGCAGGTCaggtgcggctggatcac | P13 SapI F2 R |
| 2661 | CCCGGGGATCCTCTAGAGTCaaaaaagttttgaattcttaattaattgtttccg | P16 SapI F1 F |
| 2662 | ccactcggattgTagagcaggtact | P16 SapI F1 R |
| 2663 | agtacctgctctAcaatccgagtgg | P16 SapI F2 F |
| 2664 | AGCTTGCATGCCTGCAGGTCACCatatgtatatgtattttagaactccttc | P16 SapI F2 R |
| 2665 | CCCGGGGATCCTCTAGAGTCtctttatttgtacatcggctGttctggcaagtc | P18-1 SapI F1 F |
| 2666 | taaatatgctctAcaggcacttgaa | P18-1 SapI F1 R |
| 2667 | ttcaagtgcctgTagagcatattta | P18-1SapI F2 F |
| 2668 | AGCTTGCATGCCTGCAGGTCataattttactacttgtctttcccttctatc | P18-1 SapI F2 R |
| 2669 | CCCGGGGATCCTCTAGAGTCgattattgaaaataataagacatggatttgga | P18-2 SapI F1 F |
| 2670 | attgcgatgcgaCgagctttacttg | P18-2 SapI F1 R |
| 2671 | caagtaaagctcGtcgcatcgcaat | P18-2 SapI F2 F |
| 2672 | gacttgccagaaCagccgatgtaca | P18-2 SapI F2 R |
| 2673 | tgtacatcggctGttctggcaagtc | P18-2 SapI F3 F |
| 2674 | AGCTTGCATGCCTGCAGGTCatgaaaataagagcttccgttcg | P18-2 SapI F3 R |
| 2675 | CCCGGGGATCCTCTAGAGTCctaaccgaatgatgatgaattacttct | P19 SapI F1 F |
| 2676 | tccgaagaagaaTagcaaagcaaac | P19 SapI F1 R |
| 2677 | gtttgctttgctAttcttcttcgga | P19 SapI F2 F |
| 2678 | AGCTTGCATGCCTGCAGGTCgctcttaatacaggatcattcaagtc | P19 SapI F2 R |
| 2679 | CCCGGGGATCCTCTAGAGTCggtaactgttcgctttaaaatcg | P20 SapI F1 F |
| 2680 | atcccccgctctAcggggctgtcct | P20 SapI F1 R |
| 2681 | aggacagccccgTagagcgggggat | P20 SapI F2 F |
| 2682 | AGCTTGCATGCCTGCAGGTCgtcagcaACTgaagccc | P20 SapI F2 R |
| 2683 | CCCGGGGATCCTCTAGAGTCtcgaaacaaacgaaaaggaaaga | P11.5 SapI F1 F |
| 2684 | aaccagaatagaGgagcttgcccca | P11.5 SapI F1 R |
| 2685 | tggggcaagctcCtctattctggtt | P11.5 SapI F2 F |
| 2686 | AGCTTGCATGCCTGCAGGTCcccttctcataatgagaatgtatataaccc | P11.5 SapI F2 R |
| 2690 | acagggcgaagcccatcgatttatagttacgcgcttcctcgctcactgactttaattaactgcggcgaggattaccctgt | pSynP3-1 F1-1 F |
| 2691 | gcttggatggcggctcaaga | pSynP3-1 F1-1 R |
| 2692 | cgggcattcccggcccacca | pSynP3-1 F1-2 F |
| 2693 | aatctcatcggttttttacttcgc | pSynP3-1 F1-2 R |
| 2694 | tttgatagttcagatattgttattcatgatattga | pSynP3-1 F1-3 F |
| 2695 | ttcctgaatatcctgatttaaggcta | pSynP3-1 F1-3 R |
| 2696 | attggtcattggggatctct | pSynP3-1 F1-4 F |
| 2697 | attccgctgagtagaattcg | pSynP3-1 F1-4 R |
| 2698 | ctaacgtaattctatgatacccgtg | pSynP3-1 F1-5 F |
| 2699 | ttctctccacacccccccct | pSynP3-1 F1-5 R |
| 2700 | agaataatggtttgggtcgtgt | pSynP3-1 F1-6 F |
| 2701 | gattctttctttattattttttgaaagaaaaaaataatacc | pSynP3-1 F1-6 R |
| 2702 | ggaactctgaatagttgtttgaaca | pSynP3-1 F1-7 F |
| 2703 | aactcttagtagaaaagaatttatgaaaattcttttagagaaagagcttcattgcttggt | pSynP3-1 F1-7 R |
| BK4418_F | ctctaaaagaattttcataaattcttttctactaagagttggaagagcctggttgccctcgccgctgggctggcggccgt | pSynP3-1 BB1-1 F |
| BK4130_R | gtcccacctgcttctgaatca | pSynP3-1 BB-1 R |
| BK4131_F | ggagatgagtcgtggcaaga | pSynP3-1 BB-2 F |
| BK4418_R | aagtcagtgagcgaggaagcgcgtaactataaatcgatgggcttcgccctgtggaagagcgggcttcgccctgtcgctcg | pSynP3-1 BB1-2 R |
| 2704 | tagataggaatccaaagatgaagagagaaacaaaaaatatcactacagtgtaaacgaaga | pSynP3-2 F2-8 F |
| 2705 | ctgaacagttccAGTaggttga | pSynP3-2 F2-8 R |
| 2706 | atcgttgcaattgatgttcga | pSynP3-2 F2-9 F |
| 2707 | tgattcctcctaaattgcattgatt | pSynP3-2 F2-9 R |
| 2708 | ttatgagttgggcgctttaac | pSynP3-2 F2-10 F |
| 2709 | ccgggaaacaaagagaagatg | pSynP3-2 F2-10 R |
| 2710 | tccgaagaaatgattcatcgaaat | pSynP3-2 F2-11 F |
| 2711 | tccatgaacaggatctatacatctc | pSynP3-2 F2-11 R |
| 2712 | ttaagaaagtccccgagaggg | pSynP3-2 F2-12-1 F |
| 2713 | cgggtgcgcatgatcgtgctcctgtcgttgaggcgcgccctgcccctatcggaaatagga | pSynP3-2 F2-12-1 R |
| BK4422_F | atcggtagtcaatcctatttccgataggggcagggcgcgcctcaacgacaggagcacgat | pSynP3-2 URA F |
| BK4422_R | ataatggtcaaaatcggattcaattgtcaaggcgcgcccttggcagaacatatccatcgc | pSynP3-2 URA R |
| 2714 | ggacgcgatggatatgttctgccaagggcgcgccttgacaattgaatccgattttgacca | pSynP3-2 F2-12-2 F |
| 2715 | ttcaccgtcgagaaaggaaag | pSynP3-2 F2-12-2 R |
| 2716 | aggtgcggctggatcacctc | pSynP3-2 F2-13 F |
| 2717 | agggagggcagagcttttggttttttcatgttgtcaaagagttgaacaatggttttttcg | pSynP3-2 F2-13 R |
| BK4419_F | tctttgacaacatgaaaaaaccaaaagctctgccctccctggaagagcctggttgccctcgccgctgggctggcggccgt | pSynP3-2 BB2-1 F |
| BK4419_R | atattttttgtttctctcttcatctttggattcctatctaggaagagcgggcttcgccctgtcgctcgactgcggcgagc | pSynP3-2 BB2-2 R |
| 2718 | accggtagacttgaaccttgttcctacatgacctgatcaattcgatcaggcactcgccat | pSynP3-3 F3-14 F |
| 2719 | agttataaaatatttctttttgaattttccaattttttt | pSynP3-3 F3-14 R |
| 2720 | caaaaagatgatttttgttttttaACTgtttg | pSynP3-3 F3-15 F |
| 2721 | aagtccatctattcctaatctccaa | pSynP3-3 F3-15 R |
| 2722 | ACCatatgtatatgtattttagaactccttc | pSynP3-3 F3-16 F |
| 2723 | aaaaaagttttgaattcttaattaattgtttccg | pSynP3-3 F3-16 R |
| 2724 | caaagactcagaataagtaagaatagaaaattcg | pSynP3-3 F3-17 F |
| 2725 | agcaattatatcaaatggtcaatcgaa | pSynP3-3 F3-17 R |
| 2726 | ataattttactacttgtctttcccttctat | pSynP3-3 F3-18-1 F |
| 2727 | tctttatttgtacatcggctGttc | pSynP3-3 F3-18-1 R |
| 2728 | atgaaaataagagcttccgttcg | pSynP3-3 F3-18-2 F |
| 2729 | gattattgaaaataataagacatggatttggat | pSynP3-3 F3-18-2 R |
| 2730 | gctcttaatacaggatcattcaagtc | pSynP3-3 F3-19 F |
| 2731 | ctaaccgaatgatgatgaattacttctatttaatagaatattcaattcgaagataaaatc | pSynP3-3 F3-19 R |
| BK4420_F | tattctattaaatagaagtaattcatcatcattcggttagggaagagcctggttgccctcgccgctgggctggcggccgt | pSynP3-3 BB3-1 F |
| BK4420_R | ttgatcaggtcatgtaggaacaaggttcaagtctaccggtggaagagcgggcttcgccctgtcgctcgactgcggcgagc | pSynP3-3 BB3-2 R |
| 2732 | gtcagcaACTgaagcccaagcttatggaattgttgatcttgtagcggttgaaTAGaaataa | pSynP3-4 F4-20 F |
| 2733 | ggtaactgttcgctttaaaatcg | pSynP3-4 F4-20 R |
| 2734 | actaataagagctgtatcgtctaact | pSynP3-4 F4-21 F |
| 2735 | attctttctagattcaaagactaaccac | pSynP3-4 F4-21 R |
| 2736 | cattttttcatctgtgaattgttaatcaac | pSynP3-4 F4-22 F |
| 2737 | actagacattatttgccgactacc | pSynP3-4 F4-22 R |
| 2738 | ggcccagtatcagcccgtca | pSynP3-4 F4-23 F |
| 2739 | aataataaaataaataaatatgtcgaaatgtttttgc | pSynP3-4 F4-23 R |
| 2740 | caattgaatcggttcaattgcat | pSynP3-4 F4-24 F |
| 2741 | acacgttttcgagataggaatcg | pSynP3-4 F4-24 R |
| 2742 | tttaagtccgtagcgtctaccg | pSynP3-4 F4-25 F |
| 2743 | aagtggtatctctttaggatctactcc | pSynP3-4 F4-25 R |
| 2744 | tggtttcaagatgtagaatctatgct | pSynP3-4 F4-26 F |
| 2745 | agggttatgcagcggaagattatagaacccgaacgaccgagcgcagcggcggccgcgctgataccgccgctagggataac | pSynP3-4 F4-26 R |
| BK4421_F | cagcgcggccgccgctgcgctcggtcgttcgggttctataatcttccgctgcataaccctggaagagcctggttgccctc | pSynP3-4 BB4-1 F |
| BK4421_R | aagatcaacaattccataagcttgggcttcagttgctgacggaagagcgggcttcgccctgtcgctcgactgcggcgagc | pSynP3-4 BB4-2 R |
| BK4481_F | gccgctgcgctcggtcgttcgggttctatataggttaatgtcatgataataatggtttctggaagagcctggttgccctc | pSynP3-4A BB4-1A_F |
| BK4481_R | gcgaggaagcgcgtaactataataaaaataggcgtatcacgaggccctttcgggaagagcgggcttcgccctgtcgctcg | pSynP3-1A BB1-2A_R |

**Supplementary Table 3. List of oligonucleotides for MPX screening used in this study.**

| **Name** | **Sequence** | **Description and amplicon length (bp)** |
| --- | --- | --- |
| BK3979_F | atgttcctccccacgtcaat | pSyn1 Fragment 1 (1222 bp) |
| BK3979_R | caagtgctttctgggtcgtc | pSyn1 Fragment 1 (1222 bp) |
| BK3980_F | tcgcactatacgtcaaccca | pSyn1 Fragment 1 (985 bp) |
| BK3980_R | accaaaaccaaagcaagcca | pSyn1 Fragment 1 (985 bp) |
| BK3981_F | atacggggttctgcttctgg | pSyn1 Fragment 1 (893 bp) |
| BK3981_R | tccggcatcatatccacagt | pSyn1 Fragment 1 (893 bp) |
| BK3982_F | tccttcgtaactcccggaac | pSyn2 Fragment 2 (790 bp) |
| BK3982_R | accaaccaacaaaaccacttg | pSyn2 Fragment 2 (790 bp) |
| BK3983_F | tcccaaggaaaaggccgaat | pSyn2 Fragment 2 (696 bp) |
| BK3983_R | ttgcgttgagtattgcccaa | pSyn2 Fragment 2 (696 bp) |
| BK3984_F | gggtccttcggtttgattcg | pSyn3 Fragment 3 (599 bp) |
| BK3984_R | actttggtttcattcggctcc | pSyn3 Fragment 3 (599 bp) |
| BK3985_F | cacaactcctttacgggctc | pSyn3 Fragment 3 (491 bp) |
| BK3985_R | tagagcacttcggaatggca | pSyn3 Fragment 3 (491 bp) |
| BK3986_F | agtagtggggtcctgagcta | pSyn4 Fragment 4 (397 bp) |
| BK3986_R | cgcgatttcttatgggcaca | pSyn4 Fragment 4 (397 bp) |
| BK3987_F | aatcggattgctagcctcca | pSyn4 Fragment 4 (293 bp) |
| BK3987_R | caaatcacgcccctattgcc | pSyn4 Fragment 4 (293 bp) |
| BK4528_F | ccactgttggtcatattgctct | pSynP3-1 Fragment 1 (296 bp) |
| BK4528_R | tggcagttccgtttatcgct | pSynP3-1 Fragment 1 (296 bp) |
| BK4529_F | tcagtttgaacagcaaagggc | pSynP3-1 Fragment 1 (350 bp) |
| BK4529_R | gaatacgagcaatgccgtcg | pSynP3-1 Fragment 1 (350 bp) |
| BK4530_F | tgagattccattgatacagagcca | pSynP3-2 Fragment 2 (395 bp) |
| BK4530_R | ttagaaaacgttcttggtggaa | pSynP3-2 Fragment 2 (395 bp) |
| BK4531_F | cgtcacactatgggagctgg | pSynP3-2 Fragment 2 (449 bp) |
| BK4531_R | ctaatagcccgtcgtgcgag | pSynP3-2 Fragment 2 (449 bp) |
| BK4532_F | acgttcgagaaaactctacttga | pSynP3-3 Fragment 3 (497 bp) |
| BK4532_R | ccaatttgaccactgtacattgct | pSynP3-3 Fragment 3 (497 bp) |
| BK4533_F | agtttcctttcgaaaagcaatga | pSynP3-3 Fragment 3 (547 bp) |
| BK4533_R | ctcgtcggcctgcttctatt | pSynP3-3 Fragment 3 (547 bp) |
| BK4535_F | agaagaggagccaattagataca | pSynP3-4 Fragment 4 (646 bp) |
| BK4535_R | tcaatcacttccattcctctggt | pSynP3-4 Fragment 4 (646 bp) |
| BK4536_F | agcgtggctaagtgatccaa | pSynP3-4 Fragment 4 (698 bp) |
| BK4536_R | cagtaaatggacctttatgagct | pSynP3-4 Fragment 4 (698 bp) |

**Supplementary Table 3. List of plasmids used in this study.**

| **Plasmid** | **Description** | **Source** |
| --- | --- | --- |
| pSAP | SapI domesticated pCCBAC-based cloning vector (CM; TRP) | Walker et al. 2024 |
| pCHAP3_URA | SapI domesticated pCCBAC-based vector with 17 kb *P. tricornutum* ptDNA (TRP/URA) | Walker et al. 2024 |
| pINTO _7/8 | SapI domesticated pCCBAC-based destination vector (CM; HIS) with oriT | Walker et al. 2024 |
| oriA_BB_V1 | pBR322-based chloroplast episomal (NICEori-A2-A1) vector (AMP/SPEC) | Unpublished (Lenaghan lab) |
| pTAR1 | Destination vector with ARS in the backbone (CM; TRP) | This study |
| pTAR2 | Destination vector with ARS between homology regions (CM; TRP) | This study |
| pBSM | BsmBI domesticated pCCBAC-based cloning vector (CM; TRP) | This study |
| pSynTO | SapI domesticated pCCBAC destination vector (CM; HIS) with oriT | This study |
| pSyn1 | Intermediary vector pBSM with *S.tuberosum* F1 (CM; TRP) | This study |
| pSyn2 | Intermediary vector pSAP with *S.tuberosum* F2 (CM; TRP) | This study |
| pSyn3 | Intermediary vector pSAP with *S.tuberosum* F3 (CM; TRP) | This study |
| pSyn4 | Intermediary vector pSAP with *S.tuberosum* F4 (CM; TRP) | This study |
| pStCp1.0 | Complete *S. tuberosum* plastome captured on pSynTO (CM; HIS/URA) | This study |
| pSynTOP3 | SapI domesticated pCCBAC destination vector (CM; HIS) with oriT | This study |
| pSynTOriA | SapI domesticated oriA_BB_V1 destination vector (CM; HIS) with oriT | This study |
| pSynP3-1 | Intermediary vector pSAP with *N. tabacum* F1 (CM; TRP) | This study |
| pSynP3-2 | Intermediary vector pSAP with *N. tabacum* F2 (CM; TRP) | This study |
| pSynP3-3 | Intermediary vector pSAP with *N. tabacum* F3 (CM; TRP) | This study |
| pSynP3-4 | Intermediary vector pSAP with *N. tabacum* F4 (CM; TRP) | This study |
| pSynP3-1A | Intermediary vector pSAP with *N. tabacum* F1 (CM; TRP) homology to pSynTOriA | This study |
| pSynP3-4A | Intermediary vector pSAP with *N. tabacum* F4 (CM; TRP) homology to pSynTOriA | This study |
| pSynP3 | Complete *N. tabacum* plastome captured on pSynTOP3 (CM; HIS/URA) | This study |
| pSynP3-A | Complete *N. tabacum* plastome captured on pSynTOriA (AMP/SPEC; HIS/URA) | This study |

**Supplementary Table 4. Mutations generated in the cloning of pStCp1.0.** Intermediary vectors were aligned against their corresponding reference sequences, G0 genome clones against their corresponding sequenced intermediary vectors, and G60 clones against their corresponding G0 sequences. All analyses were restricted to chloroplast-derived sequences, excluding vector backbone sequences. The table reports nucleotide substitutions and insertion/deletion events, with the number of bases affected and corresponding genomic coordinates. Homopolymer-associated insertions and deletions involving runs of more than four identical nucleotides are shaded in grey, as they are attributed to sequencing artefacts.

| **Construct** | **Sequence change** | **Mutation type** | **Location** |
| --- | --- | --- | --- |
| pSyn1 | C 🡪 T | Substitution | Downstream psbJ |
|  | C 🡪 T | Substitution | Upstream psbJ |
|  | +1 T | Homopolymer insertion | Downstream rps12 |
|  | +1 T | Homopolymer insertion | clpP intron |
|  | -2 AA | Homopolymer deletion | Upstream rpl14 |
|  | -1 A | Homopolymer deletion | Upstream rpl14 |
| pSyn2 | G 🡪 A | Substitution | 23S ribosomal RNA |
|  | +1 T | Homopolymer insertion | Upstream ndhF |
|  | G 🡪 A | Substitution | ndhA intron |
| pSyn3 | -2 AA | Homopolymer deletion | Downstream psbA |
|  | G 🡪 A | Substitution | Upstream URA3 promoter |
|  | -1 G | Homopolymer deletion | Upstream URA3 promoter |
|  | +1 A | Homopolymer insertion | Downstream URA3 |
|  | -2 CC | Homopolymer deletion | Downstream URA3 |
|  | -1 T | Homopolymer deletion | Upstream trnG-UCC |
|  | -1 T | Homopolymer deletion | atpF intron |
|  | -2 AA | Homopolymer deletion | Upstream rps2 |
|  | -1 T | Homopolymer deletion | rpoC2 CDS |
|  | T 🡪 C | Synonymous | rpoC2 CDS |
|  | +1 T | Homopolymer insertion | rpoC1 CDS |
|  | C 🡪 G | Substitution | rpoC1 intron |
| pSyn4 | -3 TTT | Homopolymer deletion | Intergenic |
|  | T 🡪 C | Substitution | Upstream ycf3 |
|  | -1 A | Homopolymer deletion | Downstream trnT-UGU |
|  | C 🡪 T | Missense (R🡪Q) | ndhK CDS |
|  | G 🡪 A | Substitution | trnV-UAC |
| pStCp1.0-1  C#1-1  G0 | -1 A | Homopolymer deletion | Upstream rpl14 |
|  | -1 A | Homopolymer deletion | Downstream 5s rRNA |
|  | +1 A | Homopolymer insertion | Downstream psbA |
|  | -1 T | Homopolymer deletion | Upstream matK |
|  | -2 AA | Homopolymer deletion | Intergenic |
|  | -1 T | Homopolymer deletion | Upstream psbI |
|  | -1 A | Homopolymer deletion | Downstream URA3 |
|  | -1 T | Homopolymer deletion | Upstream trnR-UCU |
|  | +1,338 | Insertion | Upstream atpF |
|  | +1 T | Homopolymer insertion | rpoC2 CDS |
|  | -2 TT | Homopolymer deletion | rpoC1 CDS |
|  | - 1 C | Deletion | Intergenic |
|  | -1 T | Homopolymer deletion | Downstream psbC |
|  | -1 A | Homopolymer deletion | Upstream rbcL |
| pStCp1.0-1  C#2-1  G0 | +1 T | Homopolymer insertion | Downstream rps12 |
|  | +1 A | Homopolymer insertion | Downstream rpl14 |
|  | -1 A | Homopolymer deletion | Downstream rpl14 |
|  | +1 A | Homopolymer insertion | Downstream psbA |
|  | +1 T | Homopolymer insertion | Intergenic |
|  | -1 T | Homopolymer deletion | Upstream trnR-UCU |
|  | -1 A | Homopolymer deletion | Upstream trnR-UCU |
|  | +1 T | Homopolymer insertion | Upstream atpF |
|  | +1 T | Homopolymer insertion | rpoC2 CDS |
|  | -1 T | Homopolymer deletion | rpoC1 CDS |
|  | -1 T | Homopolymer deletion | Downstream psbC |
|  | -1 A | Homopolymer deletion | Upstream rbcL |
| pStCp1.0-2  C#2-1  G0 | +1 A | Homopolymer insertion | Downstream rpl14 |
|  | -1 A | Homopolymer deletion | Downstream rpl14 |
|  | -1 T | Homopolymer deletion | rpl22 CDS |
|  | -1 A | Homopolymer deletion | Downstream 5s rRNA |
|  | +1 A | Homopolymer insertion | Downstream psbA |
|  | -1 T | Homopolymer deletion | Intergenic |
|  | -1 T | Homopolymer deletion | Upstream trnR-UCU |
|  | -1 A | Homopolymer deletion | Upstream trnR-UCU |
|  | -1 A | Homopolymer deletion | Upstream rps2 |
|  | +1 T | Homopolymer insertion | rpoC2 CDS |
|  | -1 T | Homopolymer deletion | rpoC1 CDS |
|  | -1 T | Homopolymer deletion | Upstream trnE-UUC |
|  | -1 T | Homopolymer deletion | Downstream psbC |
|  | -1 A | Homopolymer deletion | Upstream rbcL |
| pStCp1.0-2  C#3-2  G0 | -2 AA | Homopolymer deletion | Upstream rpl14 |
|  | -1 A | Homopolymer deletion | Intergenic |
|  | -1 T | Homopolymer deletion | Intergenic |
|  | -1 T | Homopolymer deletion | Upstream psbI |
|  | -1 T | Homopolymer deletion | Upstream trnR-UCU |
|  | -1 A | Homopolymer deletion | Upstream trnR-UCU |
|  | -2 TT | Homopolymer deletion | rpoC1 CDS |
|  | -1 T | Homopolymer deletion | Upstream trnE-UUC |
|  | +1 A | Homopolymer insertion | Downstream trnT-UGU |
|  | -1 A | Homopolymer deletion | Upstream rbcL |
| pStCp1.0-1  C#1-1  G60 | +1 A | Homopolymer insertion | Upstream rpl14 |
|  | +1 A | Homopolymer insertion | Downstream 5s rRNA |
|  | +1 T | Homopolymer insertion | Upstream matK |
|  | +2 AA | Homopolymer insertion | Intergenic |
|  | -1 T | Homopolymer deletion | Intergenic |
|  | +1 T | Homopolymer insertion | Upstream psbI |
|  | +1 A | Homopolymer insertion | Downstream URA3 |
|  | +1 T | Homopolymer insertion | Intergenic |
|  | +1,338 | Insertion | Upstream atpF |
|  | +1 A | Homopolymer insertion | Downstream trnT-UGU |
| pStCp1.0-1  C#2-1  G60 | -1 T | Homopolymer deletion | Downstream rps12 |
|  | +1 A | Homopolymer insertion | Downstream rpl14 |
|  | -1 T | Homopolymer deletion | Upstream atpF |
|  | - 1 C | Deletion | Intergenic |
|  | +1 T | Homopolymer insertion | Downstream psbC |
| pStCp1.0-2  C#2-1  G60 | +1 T | Homopolymer insertion | rpl22 CDS |
|  | +1 A | Homopolymer insertion | Downstream 5s rRNA |
|  | +1 T | Homopolymer insertion | Intergenic |
|  | +1 A | Homopolymer insertion | Upstream trnR-UCU |
|  | +1 T | Homopolymer insertion | atpF intron |
|  | +1 A | Homopolymer insertion | Upstream rps2 |
| pStCp1.0-2  C#3-2  G60 | +1 A | Homopolymer insertion | Upstream rpl14 |
|  | +1 A | Homopolymer insertion | Upstream rpl14 |
|  | +1 A | Homopolymer insertion | Downstream psbA |
|  | -1 A | Homopolymer deletion | Upstream matK |
|  | -1 T | Homopolymer deletion | Intergenic |
|  | +1 T | Homopolymer insertion | Upstream psbI |
|  | -1 A | Homopolymer deletion | Upstream rps2 |
|  | +1 T | Homopolymer insertion | rpoC2 CDS |
|  | - 1 C | Deletion | Intergenic |
|  | +1 T | Homopolymer insertion | Upstream trnE-UUC |
|  | -1 T | Homopolymer deletion | Downstream psbC |
|  | -1 A | Homopolymer deletion | Downstream trnT-UGU |

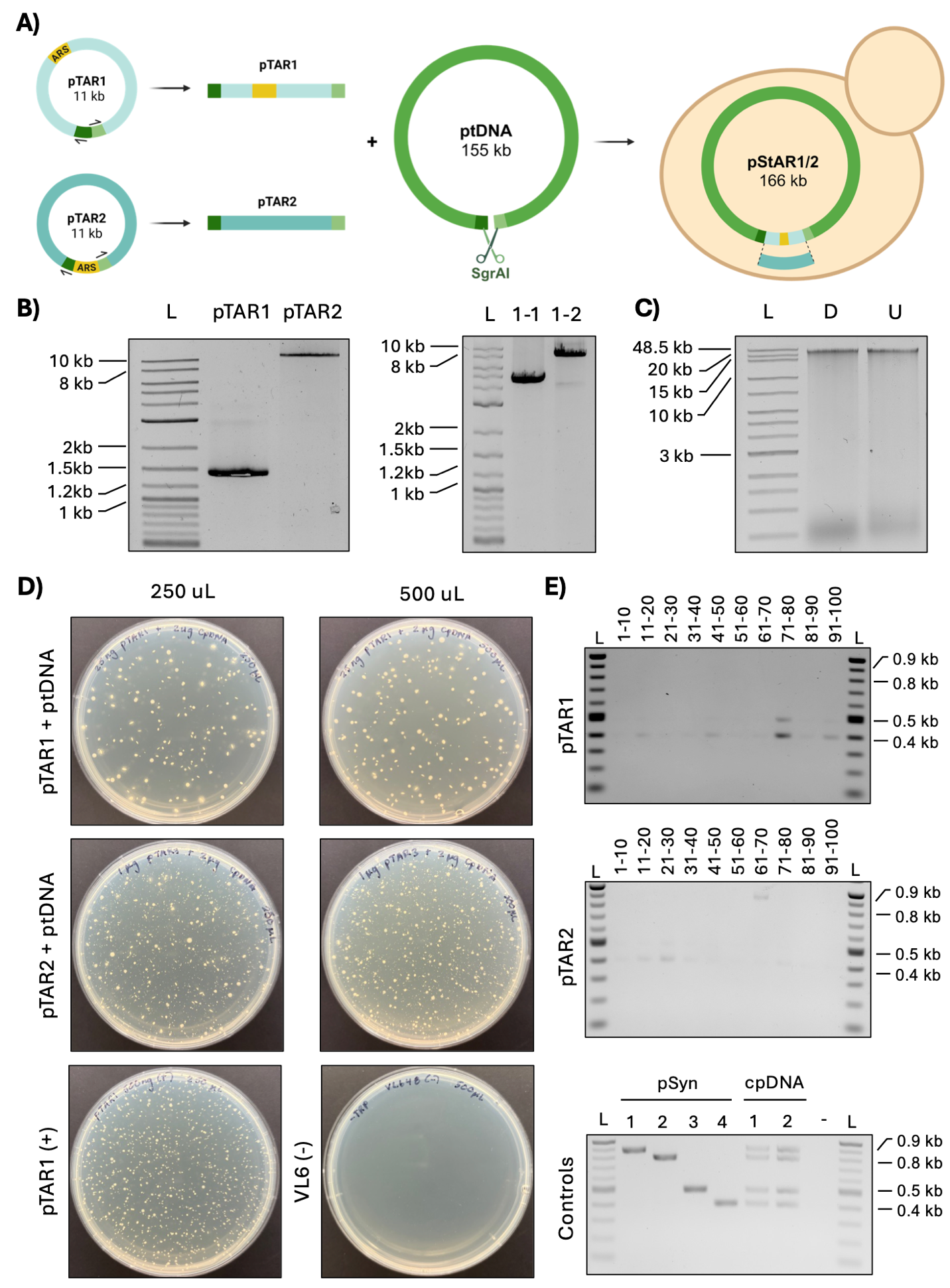

**Figure S1. TAR-cloning approach to capture the complete native *S. tuberosum* genome in yeast. A)** Two TAR vectors were designed to clone the plastome after linearization at the unique *SgrAI* recognition site within *petB*. Each vector incorporated homology regions (700-750 bp) corresponding to the 5’ and 3’ termini of the plastome. pTAR1 contained the CEN-ARS-TRP cassette within the backbone, whereas pTAR2 positioned ARS between the two homology hooks. **B)** Both vectors were linearized by PCR amplification and 1 uL of each product was analyzed by gel electrophoresis. pTAR2 was successfully amplified as a single fragment, whereas pTAR1 produced a non-specific product and was subsequently amplified as two overlapping fragments separated at the *TRP1* marker. **C)** Isolated ptDNA was digested with *SgrAI* (D) and 1 μL (~2 μg) was analyzed by gel electrophoresis alongside undigested DNA (U). **D)** Linearized TAR vectors and SgrAI-digested ptDNA were co-transformed into yeast spheroplasts. Transformations contained 20 μg ptDNA and either 25 ng pTAR1 or 1 μg pTAR2. An additional transformation with 500 ng pTAR1 was included as a control for spheroplast competency. Plates show transformants generated on synthetic dropout medium lacking tryptophan (-TRP) using a quarter and a half of the final reaction volume. E) After two rounds of passaging, MPX was performed on ten pools, each comprising ten yeast colonies. A 1 μL aliquot of each reaction was analysed by agarose gel electrophoresis. Four amplicons targeting distinct regions across the plastome were expected; however, most pools produced no more than one detectable amplicon.

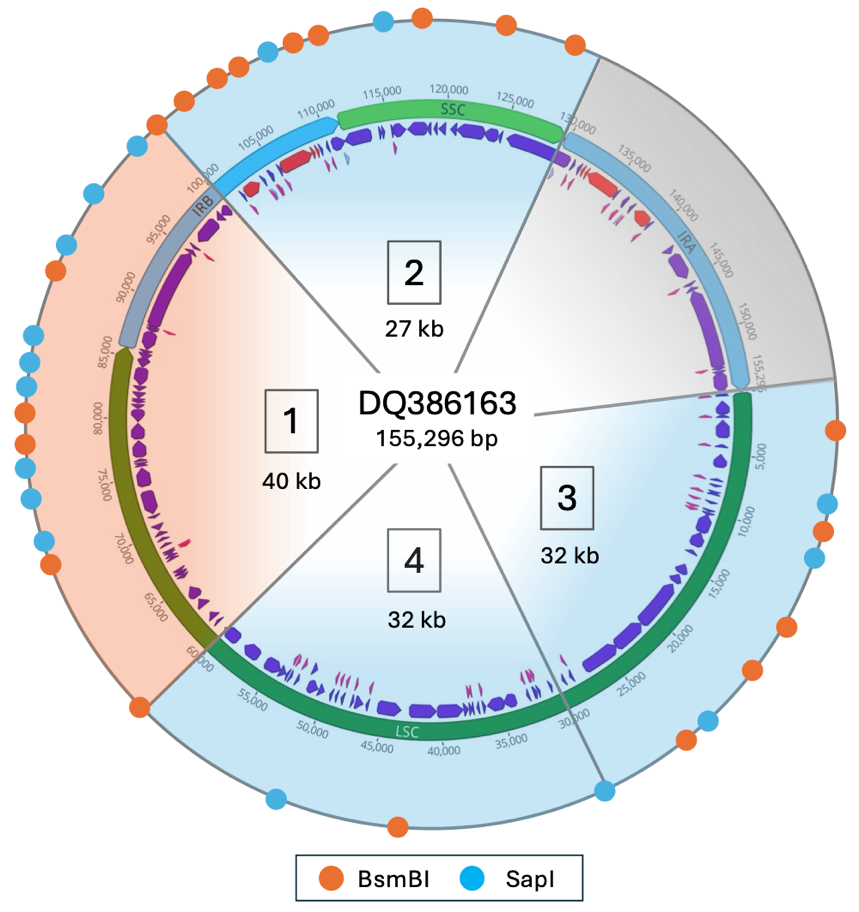

**Figure S2. Map of wildtype *S. tuberosum* L. cv. Desirée genome (Accession: DQ386136) with location of endogenous *SapI* (blue) and *BsmBI* (orange) restriction sites.** The plastome, excluding IRa (grey), was partitioned into four fragments based on the frequency of the type IIS restriction sites. The size of each chloroplast fragment is indicated for each segment.

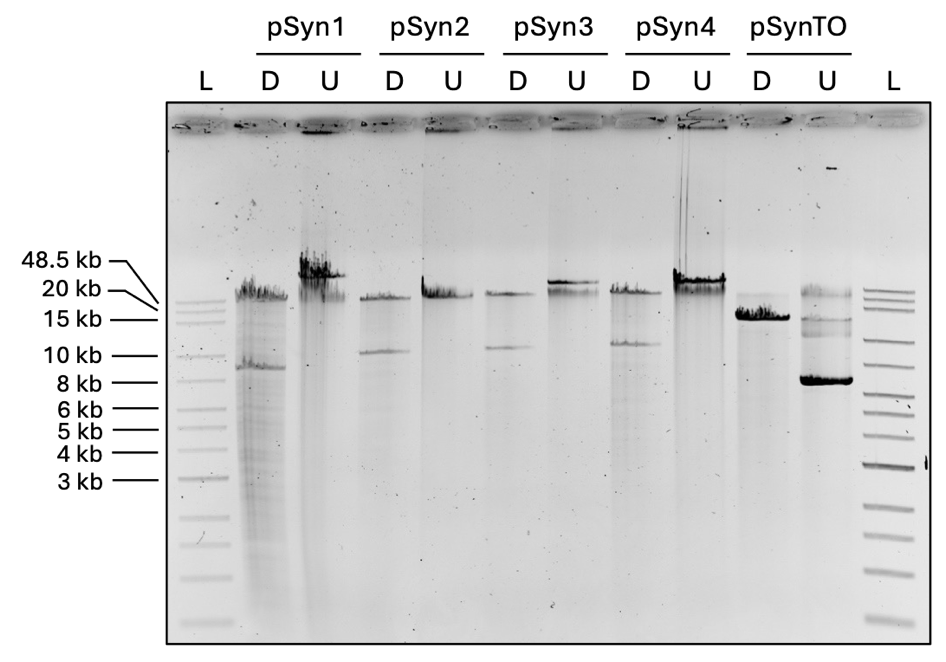

**Figure S3. Gel electrophoresis analysis of *S. tuberosum* chloroplast fragment release and destination vector linearization by restriction digest.** Intermediary (pSyn1 to pSyn4) and destination (pSynTO) vectors were digested with the appropriate enzyme, and 1 μL (~160 ng) of each reaction (D) was loaded alongside 1 μL of the corresponding undigested vector (U). For the intermediary vectors, the larger fragment released upon digestion represents the chloroplast fragment, while the 10 kb fragment represents the vector backbone. The undigested destination vector was predominantly in a highly supercoiled conformation, whereas digestion produced the expected linear fragment of 12.9 kb.

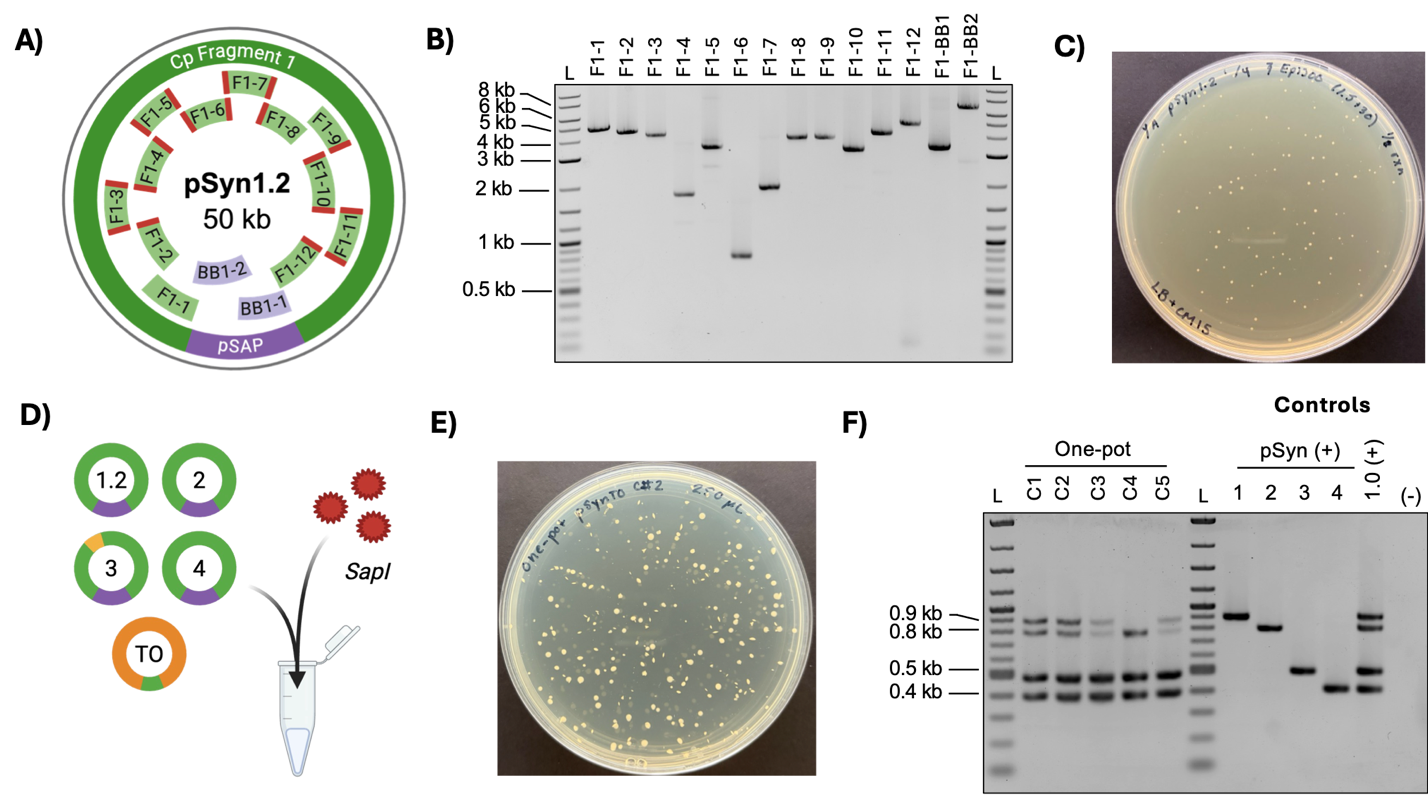

**Figure S4. One-pot digestion for whole genome assembly of pStCp1.0. A)** A second version of pSyn1, named pSyn1.2, was designed to domesticate all nine *SapI* sites (red) in Fragment 1 of the *S. tuberosum* plastome. **B)** All 14 fragments were successfully PCR amplified and analyzed by gel electrophoresis prior to assembly in yeast. **C)** Transformation of pooled yeast DNA into *E. coli* to recover assembled constructs. **D)** After sequence validation, isolated DNA of all four Sap-domesticated intermediary vectors and the destination vector were treated with *SapI* in a single reaction and the mixture was transformed into yeast spheroplasts. **E)** Hundreds of yeast colonies were generated on synthetic dropout medium lacking histidine and uracil (-HIS-URA), using one quarter the total reaction volume. **F)** MPX screening was performed on five yeast colonies, with one expected amplicon corresponding to each chloroplast fragment. Four of the five colonies produced all four expected amplicons.

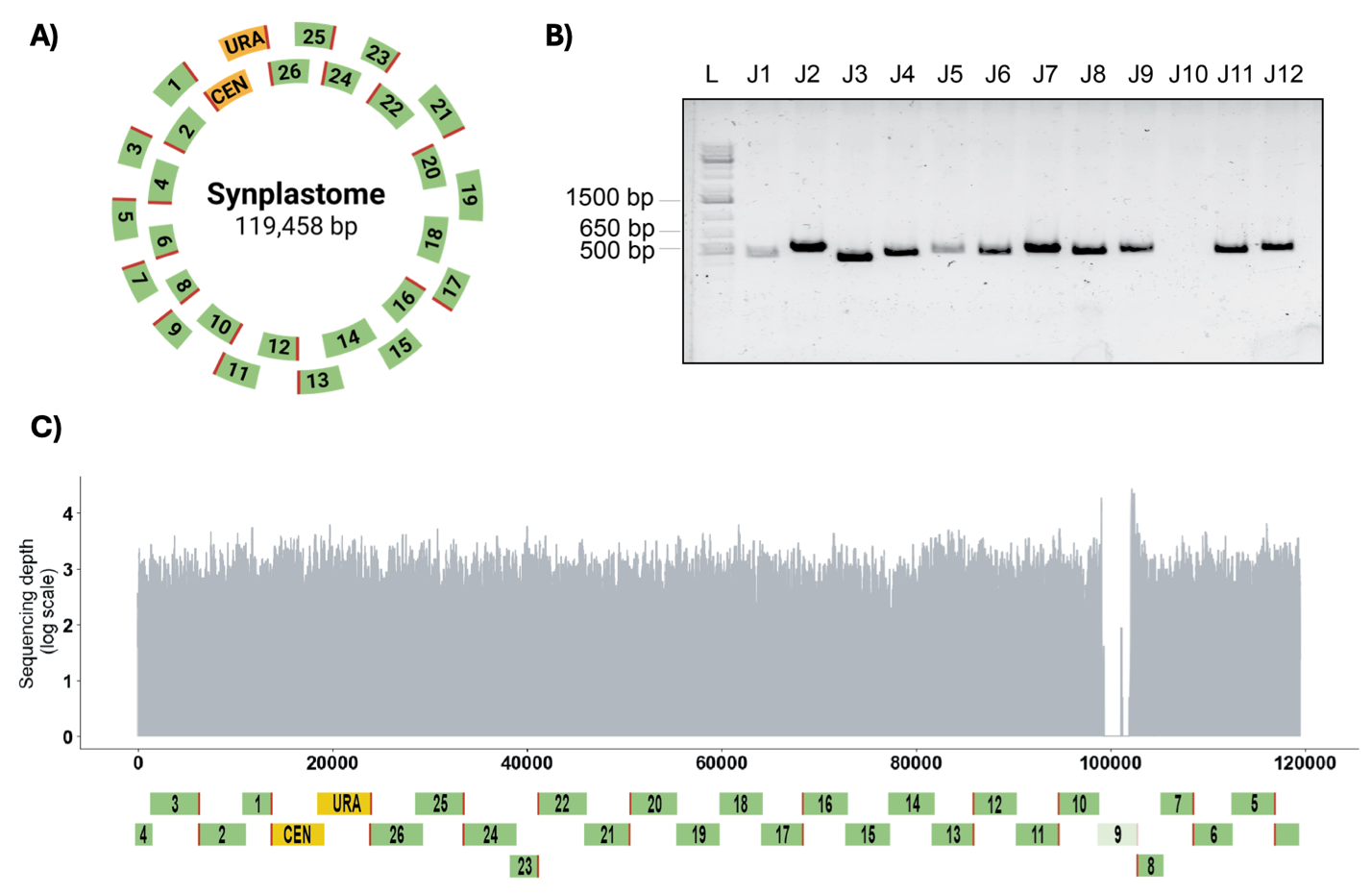
**Figure S5. PCR-based approach for cloning the recoded *N. tabacum* genome (Synplastome) in yeast.** A) Schematic of a recoded, synthetic plastome split into 28 overlapping fragments. Fragment overlaps analyzed by junction PCR are indicated colored red. B) PCR-based genotyping of the most assembled clone obtained from the 28-fragment yeast assembly of the recoded plastome. Fragment assembly from twelve junctions is presented, with the junction spanning fragments 8-9 yielding no PCR band. C) Next-generation sequencing (NGS) coverage of the most assembled clone obtained from the 28-piece yeast assembly of the recoded plastome, with a single fragment missing (fragment 9). The missing fragment was later re-instated via lambda-red recombination in *E. coli* (data not shown). The different assembly fragments are represented below the NGS trace, with backbone fragments shown in yellow and genotyped junctions shown in red.

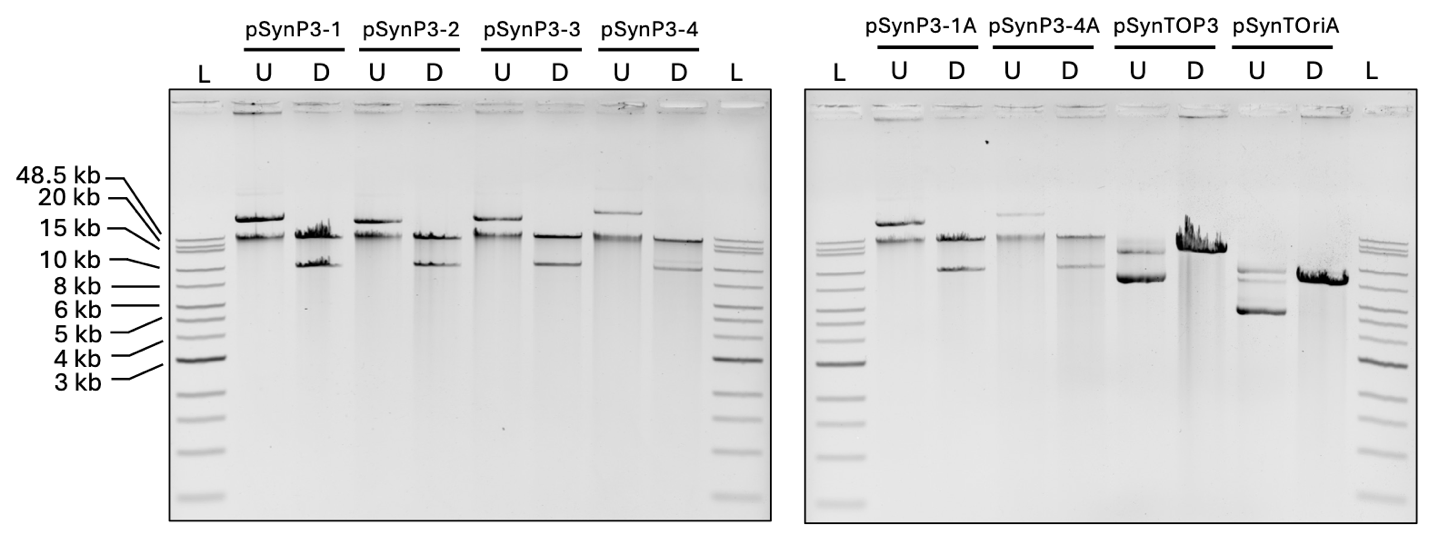

**Figure S6. Gel electrophoresis analysis of recoded *N. tabacum* chloroplast fragment release and destination vector linearization by *SapI* restriction digest.** Intermediary (pSynP3-1 to pSynP3-4, pSynP3-1A and pSynP3-4A) and destination (pSynTOP3 and pSynTOriA) vectors were digested with the appropriate enzyme, and 1 μL of each undigested vector (U) was loaded alongside 1 μL of the corresponding digested reaction (D). For the intermediary vectors, the larger fragment in the digested sample represents the released chloroplast fragment, while the 10 kb fragment represents the vector backbone. Upon digestion, the linearized destination vectors were the expected fragment lengths of 12.9 kb and 8.2 kb.

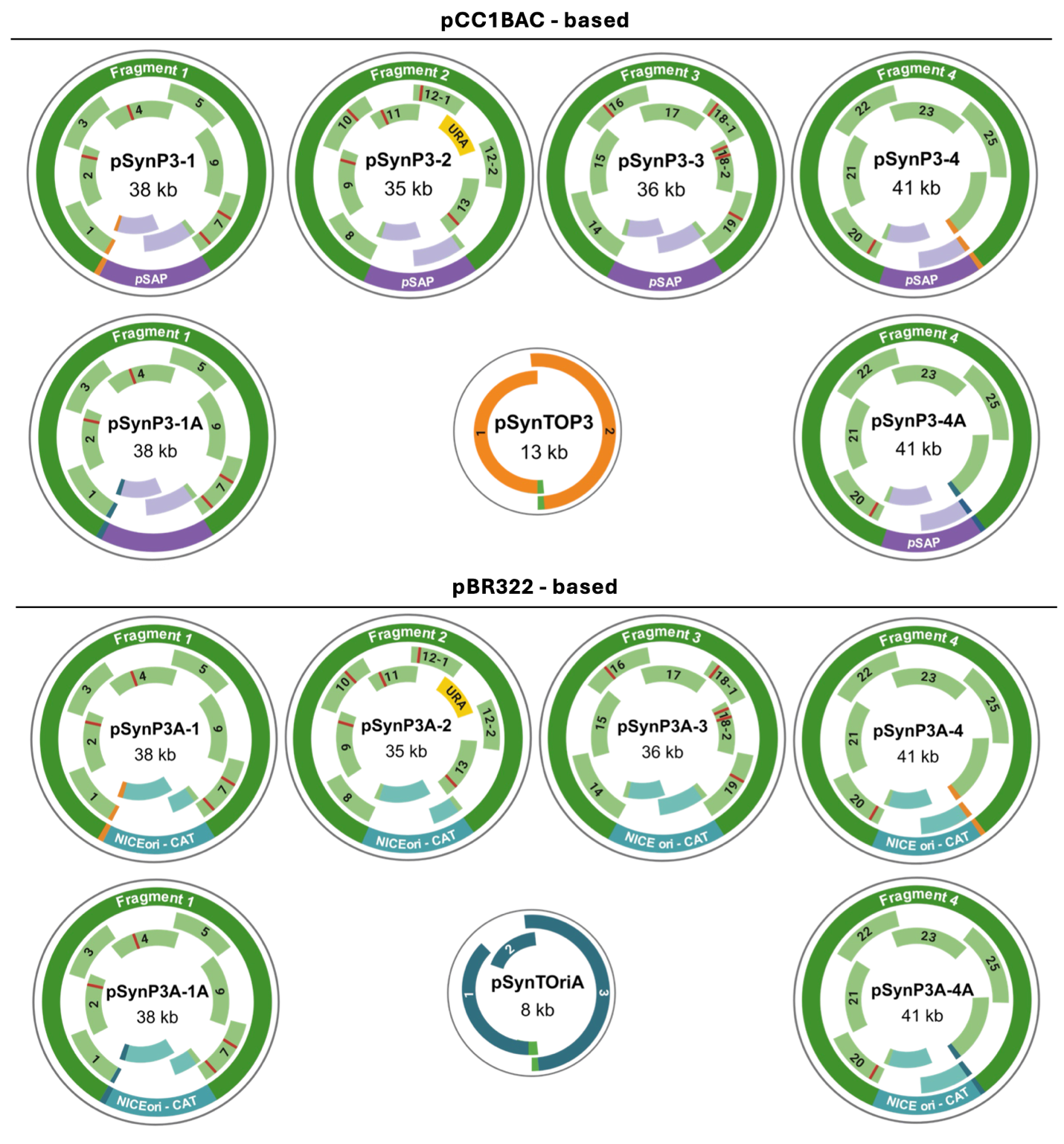

**Figure S7. Modular vector design for assembly of the recoded Nicotiana tabacum plastome.** Four plastome fragments (1–4; green) were cloned into intermediary vectors using either a pSAP-derived pCC1BAC backbone (low-copy, inducible; purple) or a pBR322-derived backbone containing NICEori-A2-A1 alongside a CEN-ARS-TRP cassette (high-copy; turquoise). Two destination vectors were designed to enable interchangeable assembly configurations: pSynTOP3, containing a pCC1BAC backbone (orange), and pSynTOriA, containing a pBR322 backbone with a CEN-ARS-HIS cassette (blue). Fragments 1 and 4 were generated with alternative homology regions specific to each destination vector, whereas fragments 2 and 3 were compatible with either destination configuration. This modular design enabled the intermediary and destination vector backbones to be independently selected, providing four possible combinations for plastome assembly.

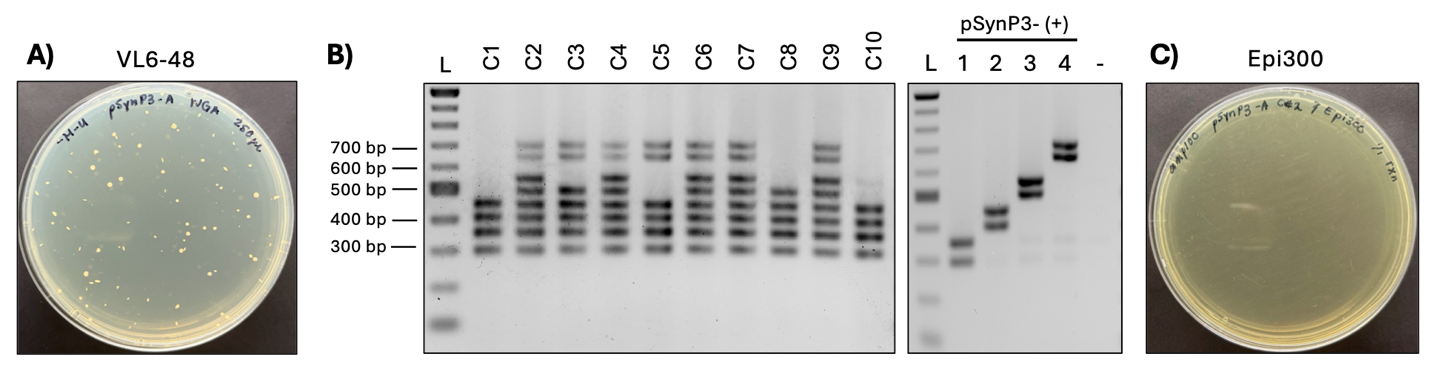

**Figure S8. Whole-genome assembly and screening of the recoded *N. tabacum* plastome using pSAP-derived intermediary vectors for capture in the pSynTOriA destination vector. A)** Yeast transformation following whole-genome assembly using intermediary vectors pSynP3-1A and pSynP3-4A and the pSynTOriA destination vector. Transformants were selected on synthetic dropout medium lacking histidine and uracil (-HIS-URA). **B)** MPX screening of ten individual yeast colonies. Eight amplicons were expected, corresponding to the four plastome fragments, with two amplicons per intermediary vector represented in the positive control. A negative, no DNA control was included. Five of the ten colonies produced the expected amplicon profile. **C)** Recovery of the assembled plastome DNA into *E. coli* Epi300 yielded no transformant colonies.
